# White matter-like astrocytes in the dorsomedial striatum regulate neuropathology and motivated behaviors in a mouse model of Huntington’s disease

**DOI:** 10.64898/2026.12.17.774926

**Authors:** Abbygail Michel, Taylor G. Brown, Ross J. Pelzel, Lorenzo Knop, Emma Reid, Miaya R. Herbst, Erin Lind, Ying Zhang, Michelle Gray, Rocio Gomez-Pastor

**Affiliations:** Department of Neuroscience, University of Minnesota Medical School, Minneapolis, MN 55455; Center for Neural Circuits in Addiction, University of Minnesota, Minneapolis, MN 55455; Minnesota Supercomputing Institute, University of Minnesota, Minneapolis, MN 55455; Department of Neurology, University of Alabama, Heersink School of Medicine, Alabama, AL 35294

## Abstract

Huntington’s disease (HD) is a neurodegenerative disease caused by a CAG repeat expansion in the *HTT* gene that predominantly affects cortico-striatal circuits. Motivational deficits are among the most prevalent neuropsychiatric symptom in HD and significantly compromise functional capacity, independence and quality of life. However, the cellular and molecular mechanisms underlying motivational dysfunction in HD remain poorly understood. Combining neuroimaging, spatial transcriptomics, selective ablation of astrocytes and behavioral studies we linked motivational deficits in HD mice with the alteration of a specific subpopulation of GFAP^+^ astrocytes associated with white matter (WM) fascicles connecting the secondary motor cortex (M2) and dorsomedial striatum (DMS). Consistent with the HD-related vulnerability of the cortico-striatal circuitry, M2 and DMS exhibited shared transcriptional alterations in biological processes related to activity-dependent transcription and axonal dysfunction. Importantly, selective ablation of GFAP^+^ astrocytes in the DMS exacerbated striatal neuropathology, increased the accumulation of axonal mutant HTT aggregation, altered WM fascicle organization, and differentially affected reward-directed motivation and spontaneous behavioral engagement. Collectively, our findings identified a spatially and molecularly distinct WM-like astrocytic population in the striatum that modulates striatal neuropathology and motivated behaviors in HD, highlighting the functional significance of astrocytic heterogeneity in disease pathogenesis.

## Introduction

Huntington’s disease (HD) is a neurodegenerative disease caused by a CAG repeat expansion in the *HTT* gene that produces a dysfunctional mutant protein (mHTT) prone to misfolding and aggregation^1, 2^. mHTT is expressed in virtually all cell types in the body although it preferentially affects medium spiny neurons (MSNs) in the striatum^3, 4^. HD is traditionally considered a motor disorder and manifests with severe motor decline, involuntary movements and bradykinesia.

However, HD patients also present cognitive and neuropsychiatric alterations, well before motor symptom onset ^5, 6^ which can be particularly burdensome for patients and their families^7, 8, 9, 10^. Disturbances in motivation are prominent features of HD and can manifest clinically as apathy, one of the most prevalent and debilitating neuropsychiatric symptoms associated with reduced functional capacity, loss of independence, and diminished quality of life^11, 12, 13^. Motivation encompasses multiple behavioral processes, including the initiation and maintenance of goal-directed activities, reward valuation, and willingness to expend effort. Although apathy and motivational disturbances in HD have been associated with progressive neurodegeneration, the cellular and molecular mechanisms underlying alterations in these behavioral processes remain poorly understood^14^. Understanding how HD affects distinct components of motivated behavior may provide insights into the biological basis of motivational disturbances in patients.

Motivated behaviors are primarily regulated by interconnected cortico-striato-limbic circuits that integrate reward valuation, effort expenditure, action selection, emotional processing, and behavioral initiation^15, 16, 17^. Both cortical atrophy and striatum degeneration are hallmarks of HD and become more pronounced as the disease progresses, although striatal alterations manifest earlier^5, 6^. Since motivational alterations are observed in prodromal HD and worsen as disease progresses^13, 18, 19^, it is reasonable to hypothesize that such alterations could result from specific cellular and/or molecular changes within the cortico-striatal system. The striatum can be subdivided into dorsal, central, and ventral territories, with the dorsal striatum primarily involved in motor and cognitive functions and the ventral striatum predominantly implicated in reward processing^20, 21^.

Although mHTT aggregation is distributed throughout the whole striatum, the dorsal striatum presents greater degeneration than central/ventral areas^2^. The dorsal striatum can be further subdivided into dorsomedial (DMS) and dorsolateral (DLS) regions, with the former playing a critical role in the regulation of goal-directed behaviors^22, 23, 24^. However, the specific contribution of DMS dysfunction to motivational deficits and apathy in HD remains poorly understood.

Evidence from clinical studies linking systemic inflammation and white matter (WM) lesions to apathy suggests that inflammatory processes and WM integrity may influence the regulation of motivated behavior ^25, 26, 27, 28^. Inflammation and WM atrophy are found in the striatum of patients and mouse models of HD and different mechanisms have been proposed to explain alterations in these processes ^29, 30, 31, 32^. Astrocyte dysfunction in HD has been implicated in neuroinflammation and may contribute to WM pathology^33, 34, 35^. Astrocytes possess a variety of homeostatic, synaptic, and neuroprotective functions^36, 37^, but they can also present neurotoxic properties in certain contexts associated with inflammation, aging, and neurodegeneration^38, 39, 40^. In HD, neuronal dysfunction and loss of MSNs in the striatum is accompanied by increased astrocyte density and changes in astrocyte function ^41, 42, 43, 44^. Importantly, removing mHTT from astrocytes ameliorates HD-related phenotypes in mouse models of HD^45^. Astrocyte dysfunction has previously been associated with mood and other neuropsychiatric disorders^46, 47, 48^ and recent studies in rat models of neuroinflammation showed that modulation of astrocyte activity within the DMS can restore neuroinflammation-mediated alteration in goal-directed behaviors^49^.

Astrocytes are a heterogeneous population of cells with diversity in morphology and anatomical distribution. They are broadly categorized into two major types: protoplasmic, the most prevalent and best characterized subtype, which are primarily associated with synapses and grey matter, and fibrous, which are predominantly found in WM^50, 51, 52, 53, 54^. Recent single cell (sc) and nucleus (sn) RNA-seq studies have revealed extensive transcriptional heterogeneity among astrocytes, identifying distinct subpopulations characterized by region-specific and condition-dependent gene expression profiles ^50, 55, 56^. Upregulation of the astrocytic glial fibrillary acidic protein (GFAP) is considered a canonical marker of astrocyte reactivity, and it is associated with stressful and or pathological processes^57, 58, 59^. The accumulation of GFAP^+^ astrocytes is a prominent feature of HD neuropathology and is widely used as a marker of astrogliosis^41, 43^. However, the identity and functional properties of these astrocytes remain unclear, particularly whether they represent a distinct astrocytic subpopulation and whether their accumulation exerts protective or detrimental effects.

In this study, we investigated the identity and functional significance of GFAP^+^ astrocytes accumulating in the striatum of HD mouse models focusing on their spatial distribution and their contribution to HD-associated neuropathology and distinct aspects of motivated behaviors.

Combining neuroimaging, spatial transcriptomics, targeted astrocyte ablation and behavioral analyses, we found that GFAP^+^ astrocytes in the HD striatum exhibit transcriptional features characteristic of WM fibrous astrocytes and that preferentially accumulate around M2-derived axonal fascicles within the DMS. Importantly, selective ablation of these WM-like astrocytes exacerbated HD-associated neuropathology, disrupted WM fascicle organization, and differentially affected reward-directed motivation and spontaneous behavioral engagement.

## Results

### Dorsomedial striatal GFAP⁺ astrocytes in HD mice preferentially associate with secondary motor cortex-derived axonal fascicles and share transcriptional features with WM astrocytes

Enhanced accumulation of GFAP^+^ astrocytes within the striatum is a hallmark of astrogliosis in HD models and patients with HD and early studies in postmortem brains from patients with HD revealed an enhanced accumulation of GFAP^+^ astrocytes in dorsal regions of the caudate compared to ventral regions that increased with disease severity^60^. However, the mechanisms underlying this distinctive spatial distribution of astrogliosis and their potential consequences for disease pathology have remained unexplored. To address this issue, we utilized two HD mouse models, the knock-in zQ175 and the BACHD, and subdivided the mouse striatum into dorsal (d) or centro/ventral (c/v) and focused our analysis within the medial region: dorsomedial striatum (DMS) and centromedial/ventral striatum (CM/VS), allowing us to assess the regional distribution of GFAP⁺ astrocytes along the dorsoventral axis. We utilized aged mice (∼18-20 months) since it has been previously reported that GFAP^+^ astrocytes accumulate at older ages^43^. We found that GFAP^+^ astrocytes in the DMS showed enhanced accumulation around and along MBP^+^ WM fascicles of passage in both HD mouse models (**Fig. 1A-D**). In both HD mouse models, the accumulation of GFAP^+^ astrocytes was greater in the DMS than in CM/VS striatum although such accumulation was more consistent in zQ175 compared to BACHD (**Fig. 1A-E**). Importantly, These results were consistent with our previous findings showing a preferential association of GFAP^+^ astrocytes in the striatum with axonal bundles^43^. The preferred spatial accumulation of GFAP⁺ astrocytes in the HD DMS and association with WM fascicles was also observed in WT littermates of both HD mouse models, albeit to a substantially lesser extent. We also found that the size of GFAP^+^ WM fascicles in both genotypes was significantly larger than GFAP^-^ WM fascicles and that GFAP^+^ WM fascicles were significantly smaller in zQ175 compared to WT (**Fig. S1**). Importantly, changes in the size of WM fascicles between WT and zQ175 mice were not associated with changes in oligodendrocyte precursor cell (Olig2) density (**Fig. S2**). These findings suggested that the association of GFAP^+^ astrocytes with WM fascicles in the DMS may represent a physiological phenomenon that affects a subset of WM fascicles and that this process becomes exacerbated under disease conditions.

**Figure 1.**
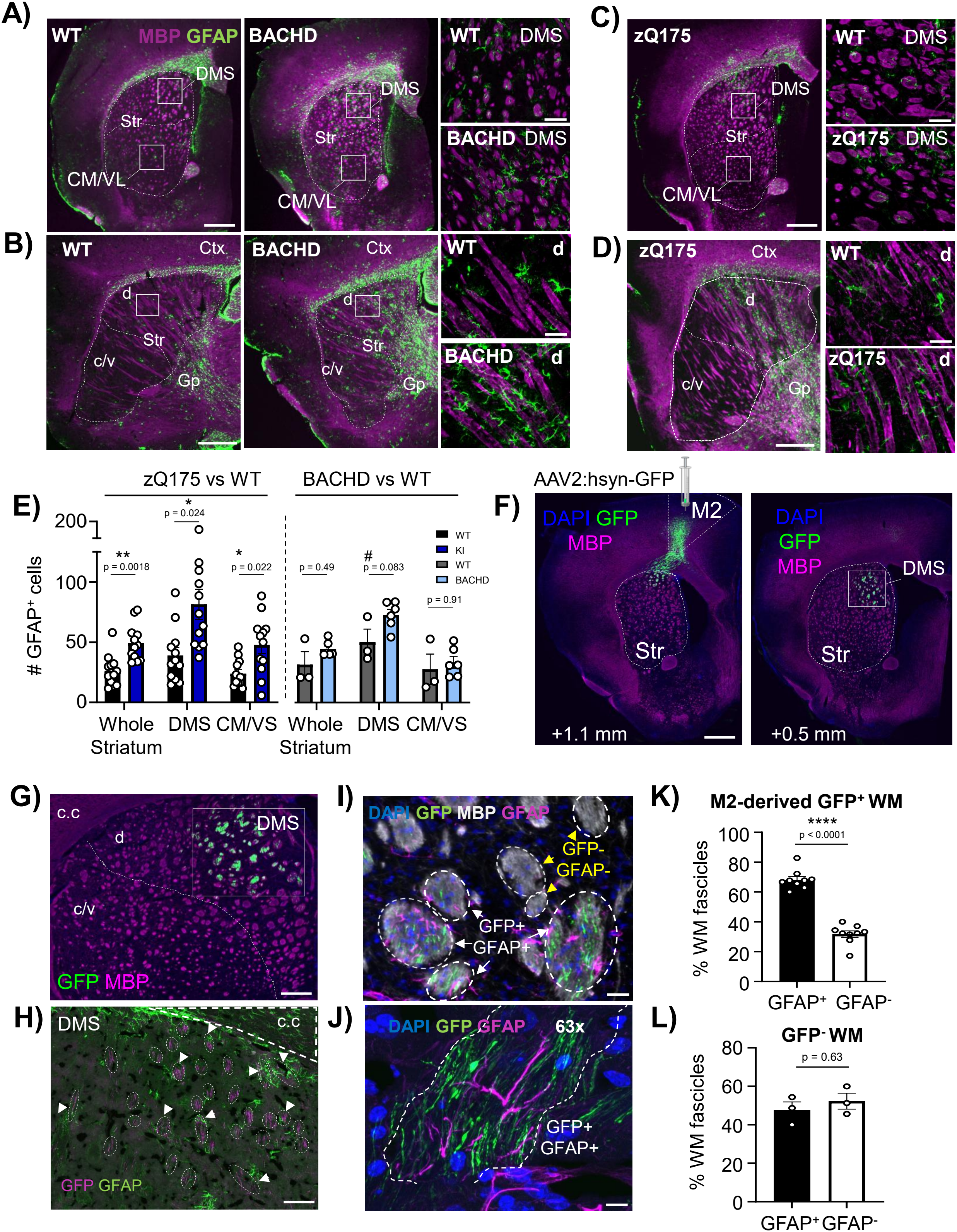
GFAP⁺ astrocytes increase their accumulation along M2-derived white matter fascicles in the dorsomedial striatum of HD mice. **(A, B)** Coronal and sagittal sections immunostained with GFAP and MBP in WT (FvB/NJ mice) BACHD mouse brains (16-20 months old). Dotted outline represents the whole striatum and separates the dorsal and ventral striatum. Squares represent dorsomedial (DMS) or dorsal (d) striatum and centromedial/ventral (CM/VS) or central/ventral (c/v) striatum. DAPI stains nuclei. Scale bar: 500 µm. Scale bar: 100 µm. **(C, D)** Coronal and sagittal sections immunostained with GFAP and MBP in WT (C57BL/6J) and zQ175 mouse brains (18 months old). DAPI stains nuclei. **(E)** Quantification of GFAP^+^ cells in WT (C57BL/6J) and zQ175 mice (n=12 mice/genotype) and WT (FvB/NJ mice) and BACHD mice (n=3-6 mice/genotype) from A-D. (F) Representative images of two consecutive brain sections showing GFP and MBP after injection of AAV2-hsyn-eGFP into the M2 of zQ175 mice. DAPI stains nuclei. Scale bar: 500 µm. **(G)** DAPI, GFP, and MBP staining in the DMS of zQ175 mice injected with AAV2-hsyn-eGFP in the M2. **(H)** GFP and GFAP staining in the DMS of zQ175 mice injected with AAV2-hsyn-eGFP in the M2. c.c. represents corpus callosum. White matter fascicles were outlined in dotted circles. Arrow heads represent GFAP^+^ GFP^+^ structures. Scale bar: 500 µm. **(I)** DAPI, GFP, MBP, GFAP staining in the DMS of mice injected with AAV2-hsyn-eGFP in the M2. Representative white matter fascicles were outlined in dotted circles in a coronal slice. Yellow arrows represent GFP^-^ GFAP^-^ fascicles. White arrows represent GFP^+^ GFAP^+^ fascicles. Scale bar is 50 µm. **(J)** GFP and GFAP staining in the DMS of zQ175 mice injected with AAV2-hsyn-eGFP in the M2. DAPI stains nuclei. Dotted line represents a GFP+ fascicle in a sagittal section. **(K, L)** Quantifications of (I). **(K)** % of GFAP^+^ or GFAP^-^ fascicles out of total GFP^+^ fascicles (3 images/mouse from 3 injected mice). **(L)** % of GFAP^+^ or GFAP^-^ fascicles out of total GFP^-^ fascicles (3 injected mice). Error bars in E, K and L denote mean ± SEM. Statistical analyses in E, K and L correspond to Paired t-test. All p-values are shown; ^#^p < 0.1, *p < 0.05, **p < 0.01, ****p < 0.0001.

We then interrogated the origin of the WM fascicles associated with GFAP+ astrocytes and their potential association with HD pathophysiology. We consulted the Mouse Connectivity feature of the Allen Brain Atlas (Allen Mouse Brain Connectivity Atlas) to narrow down potential brain areas that might project through the DMS, where GFAP^+^ astrocytes accumulate with WM fascicles^43^. Based on available tracing experiments from different cortical and frontal regions (#277957908, #277957202, #177459319, and #122642490) we determined that the most likely source of DMS fascicles was the secondary motor cortex (M2)^43^. To confirm the origin of GFAP^+^ WM fascicles in the DMS, we conducted viral tracing experiments in zQ175 mice using an AAV2:hsyn-eGFP injected into the M2 (**Fig. 1F, G, Fig. S3A, B**). GFP traces confirmed M2 projection into and through the DMS. We then conducted analyses to assess whether GFP^+^ white matter fascicles derived from M2 (GFP^+^ WM) were associated with GFAP^+^ astrocytes (**Fig. 1H-L, Fig. S3C, D**). We found that ∼70% of GFP^+^ WM fascicles were GFAP^+^ while ∼30% were GFAP^-^ (**Fig. 1K**). On the contrary, when assessing the % distribution of GFAP^+^ or GFAP^-^ in GFP^-^ WM fascicles we found no significant difference (**Fig. 1L**). These results demonstrated that GFAP^+^ astrocytes were predominantly associated with M2-derived WM fascicles. Interestingly, GFAP+ astrocytes associated with WM fascicles exhibited fewer, straighter, and less branched processes (**Fig. 1J, Fig. S3D**), resembling typical fibrous astrocytes^52, 54^.

The selective accumulation of GFAP⁺ astrocytes in the DMS and their preferential association with WM fascicles prompted us to investigate whether this pattern reflects distinct astrocyte transcriptional identities or locally induced changes in astrocyte state. These observations also raised the question of whether GFAP^+^ WM-associated astrocytes share molecular features with canonical WM astrocytes, despite residing within the predominantly gray matter (GM) environment of the striatum, and whether these features vary along the dorsal-ventral axis. To address these questions while preserving anatomical context, we performed 10x Genomics Visium spatial transcriptomic analyses of WT and zQ175 coronal sections encompassing M2 and the striatum, enabling us to relate astrocyte transcriptional profiles to regional location (**Fig. 2A, B**). The initial analysis presented autogenerated clusters of groups of spots that have similar transcriptional signatures across the brain section. These clusters presented differing gene signature grouping between dorsal and central/ventral regions of the striatum for both WT and zQ175 samples. For these analyses we maintained the previous defined striatal regions; DMS and CM/VS and included the subdivision of dorsolateral striatum (DLS) and centrolateral/ventral striatum (CL/VS) and conducted differential gene expression (DGE) analyses between zQ175 and WT mice. We found that the DMS presented the highest number of DGEs compared to DLS, CM/VS and CL/VS and M2 (**Fig. 2C, Supplementary File 1**).

**Figure 2.**
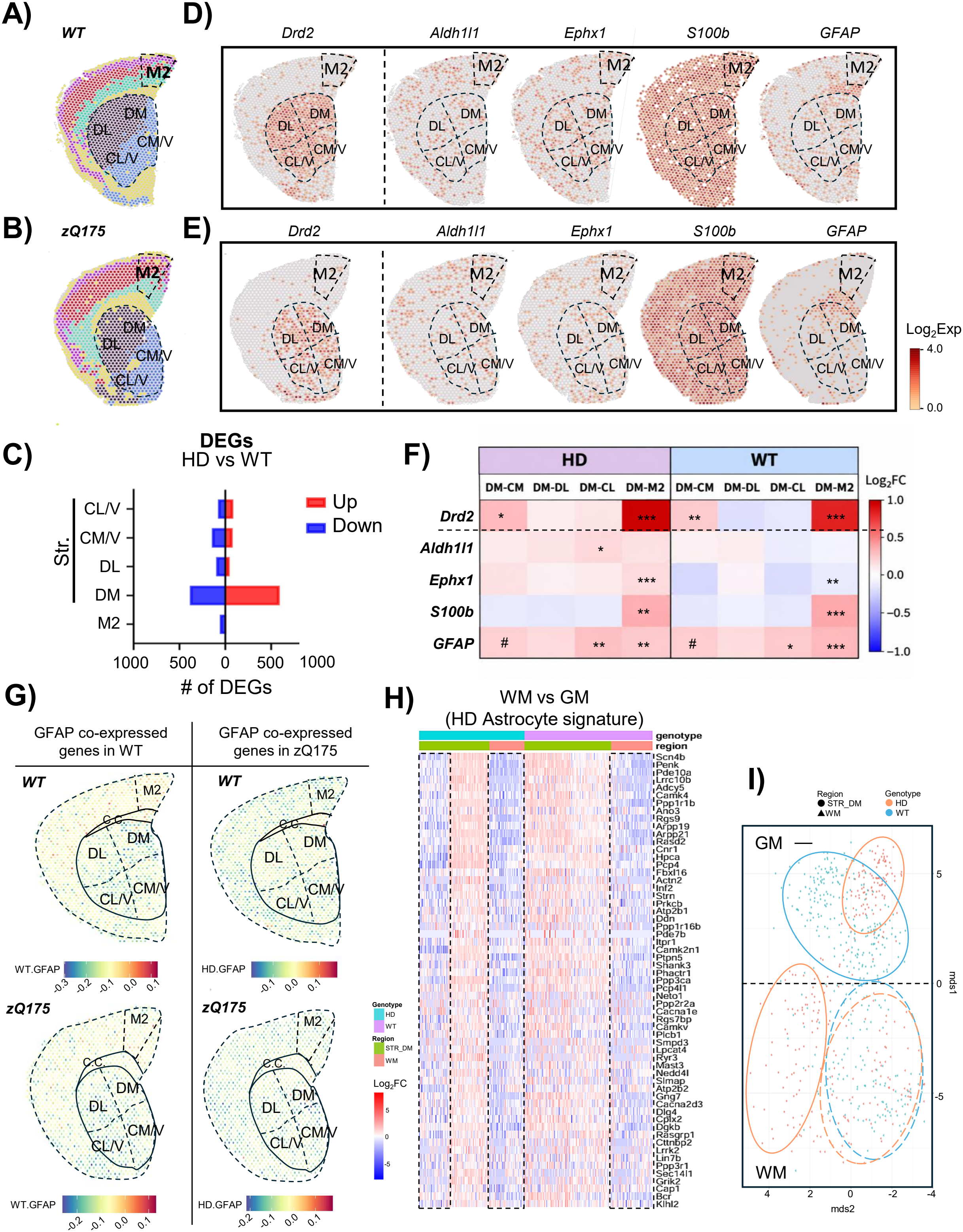
GFAP^+^ astrocytes in the dorsal striatum of HD mice share transcriptional features of white matter astrocytes. (A, **B)** Image of graph-based groups generated by 10x Genomics Loupe Browser for WT and zQ175 slice. Spots of the same color share similar overall gene expression profiles. Dashed outlines delineate the secondary motor cortex (M2) and the striatal territories labeled DM, DL, CM, and CL/V. **(C)** Number of significantly upregulated and downregulated differentially expressed genes (DEGs) in the M2, DM, DL, CM/V, and CL/V striatum in zQ175 compared to WT. **(D, E)** Log2 expression of Drd2, Aldh1l1, Ephx1, S100b, and GFAP in WT and zQ175 slices (A-B). **(F)** Log2FC of genes from D-E in the DMS compared to other regions. Wilcox analyses were conducted to assess significance. ^#^p < 0.1, *p < 0.05, **p < 0.01, ***p < 0.001. (n=2 slices/genotype). **(G)** COTON analysis of the expression of the top 100 genes co-expressed with GFAP in WT slice and the top 100 genes co-expressed with GFAP in zQ175 slice. **(H)** Heatmap showing expression of the HD astrocyte signature genes^44^ in DMS or grey matter spots and WM spots in zQ175 and WT. **(I)** Principal component analysis of WM and DM spots.

To address whether enhanced transcriptional changes in the DMS also reflected regional variations in key astrocyte markers we studied the spatial expression profile of four different astrocyte markers; GFAP, S100b, Ephx1 and Aldh1l. These makers were chosen based on previously published sc-RNA-seq studies in human HD striatum compared to unaffected individuals where each of these markers corresponded to a transcriptional distinct population of astrocytes^56^. Drd2 was used as an MSN marker to identify the striatum. Comparative analyses across the different striatum subregions and the M2 revealed higher GFAP, S100b, and Ephx1 expression in the DMS than in M2 in both zQ175 and WT mice, whereas Aldh1l1 showed comparatively modest regional variation (**Fig. 2D-F, Supplementary File 2-5**). GFAP expression was also significantly higher in the DMS than in the CL/VS striatum in both genotypes and was trending higher in the DMS compared to the CM/VS. On the contrary, S100b, Ephx1 and Aldh1l presented no statistical difference between dorsal (DMS + DLS) and central/ventral (CM/VS + CL/VS) regions within genotypes indicating the expression of these astrocyte markers is homogeneously distributed throughout the striatum (**Fig. 2F, Supplementary File 6**). These results aligned with a spatial organization of GFAP^+^ astrocytes along the dorsal-medial axis (**Fig. 2F**). Intriguingly, GFAP expression comparison between WT and zQ175 did not show a significant difference (**Supplementary File 1**) despite the enhanced levels of GFAP^+^ astrocytes observed by immunofluorescence in zQ175 compared to WT (**Fig. 1A-E**). We attributed this discrepancy to either differences between transcript abundance and protein-associated cytoskeletal remodeling and/or variations in the spatial averaging inherent in the transcriptomic analysis.

We next investigated whether GFAP^+^ astrocytes transcriptionally differ between WT and zQ175. We used COTAN to identify the top 100 genes positively associated with GFAP in DMS spots from WT and zQ175 mice separately. We then mapped the relative expression of each signature across tissue sections to assess its regional distribution (**Fig. 2G**). Spatial mapping of the WT-derived DMS-GFAP co-expression signature revealed a broad striatal distribution that differed from surrounding cortical regions and corpus callosum (c.c), indicating a conserved striatal transcriptional profile. This striatal-cortical distinction remained apparent when the WT-derived signature was mapped onto zQ175 tissue, suggesting preservation of baseline regional features of the GFAP-associated program. In contrast, the HD-derived signature showed a more spatially restricted distribution. In zQ175 sections, lower signature scores characterized the DLS, CM/VS and CL/VS territories and extended into cortical regions, whereas the DMS and c.c. exhibited similar, relatively higher scores. The representation of the HD-derived signature in the WT c.c. further suggested that it captures features of a pre-existing WM-associated program. Together, these patterns supported a distinction between the broadly striatal WT-derived signature and the HD-derived signature, which highlights transcriptional similarities between the GFAP^+^ astrocytes in the DMS and fibrous astrocytes in the c.c. in HD mice.

The preferential association of GFAP⁺ astrocytes with WM fascicles in the DMS, together with the spatial similarities between the HD-derived GFAP co-expression signature in the DMS and c.c., prompted us to examine this transcriptional relationship more directly. We examined the expression of 61 genes previously linked to an HD-related astrocyte signature^44^, spanning calcium signaling, G protein-coupled receptor (GPCR) signaling, neurotransmitter regulation, and structural and metabolic homeostasis, in GFAP⁺ visium spots from WT and zQ175 mice (**Fig. 2H**). Spots with astrocyte-like expression profiles were identified by reference-based annotation with SingleR v2.6.0^61^ and broad cell-type labels came from DropViz metacell expression profiles^62^. WM astrocytes (finer astrocyte labels) were defined based on WM astrocyte populations previously defined^63^. A Visium spot can capture transcripts from several cells, so these labels described spot-level expression profiles rather than definitive assignments of individual cell types. We compared the transcriptional pattern of GFAP^+^ astrocytes found in the DMS with the profile of WM-associated (fibrous) astrocytes^63^. In WT mice, there was a distinct transcriptional pattern between the GFAP^+^ astrocytes present in the DMS and those of WM which showed a clear downregulation of the HD-astrocyte signature compared to striatal astrocytes. An even greater downregulation of the 61-gene signature was found in HD-WM astrocytes compared to WT-WM astrocytes. Interestingly, within the HD-DMS we found two distinct populations, one that resembled the expression pattern of WT-DMS and another that resembled the expression pattern of HD-WM (**Fig. 2H**). Principal component analyses further demonstrated that WM reference profiles showed substantial overlap between WT and HD mice, whereas DMS striatum profiles exhibited greater genotype-associated differences (**Fig. 2I**). WT-DMS spots formed a broad distribution, while HD-DMS spots appeared to segregate into two groups; one partially overlapping with WT-DMS and one positioned within the WM-associated profile. However, this group remained separated from the WM reference distributions along the horizontal axis. Altogether, these findings highlighted astrocytic heterogeneity within the HD-DMS and identified a subset of GFAP^+^ astrocytes that share morphological and transcriptional features with WM fibrous astrocytes while exhibiting a distinct disease-associated transcriptional profile.

### Dorsomedial striatum and M2 share transcriptional dysregulation in activity-dependent transcription and neuronal structure-axonal reorganization

The secondary motor cortex (M2/MOs) remains relatively understudied in HD. Although a limited number of studies have implicated M2 dysfunction in behavioral alterations, its transcriptional changes and cellular neuropathology remain poorly characterized. We conducted broad neuropathological assessments of the M2 in zQ175 mice and found no significant changes in neuronal (NeuN) or microglia (Iba1) abundance compared to WT mice (**Fig. S4A-D**). However, lack of changes in these two markers have also been reported in zQ175 ^64^ and therefore do not necessarily establish lack of neurodegeneration. When assessing the levels of mHTT aggregation, we found a notable presence of mHTT aggregates in the M2 but presented significantly less aggregation burden than the primary motor cortex (M1/MOp) (**Fig. S4E, F**). We then looked at GFAP^+^ astrocytes and found that there were significantly more GFAP^+^ astrocytes in zQ175 mice than WT (**Fig. S4G, H**). Imaging was conducted in sections spanning approximate cortical layers I-III and V-VI (**Fig. S4G**). GFAP^+^ astrocytes were rarely found in upper cortical layers (I-III) and there were significantly more GFAP^+^ astrocytes in deep cortical layers in both WT and zQ175 mice (**Fig. S4H**). Within these deep cortical layers, zQ175 mice had significantly more GFAP^+^ astrocytes than WT mice (**Fig. S4H**). Importantly, both layers V and VI are the only cortical regions that contain projections that pass through the striatum. These findings prompted us to investigate gene expression changes within the M2 and the DMS, reasoning that alterations in deep-layer M2 projection neurons could affect their traveling axons and elicit local responses within the DMS that contribute to the preferential association of GFAP⁺ astrocytes with these projections (**Fig. 3A**).

**Figure 3.**
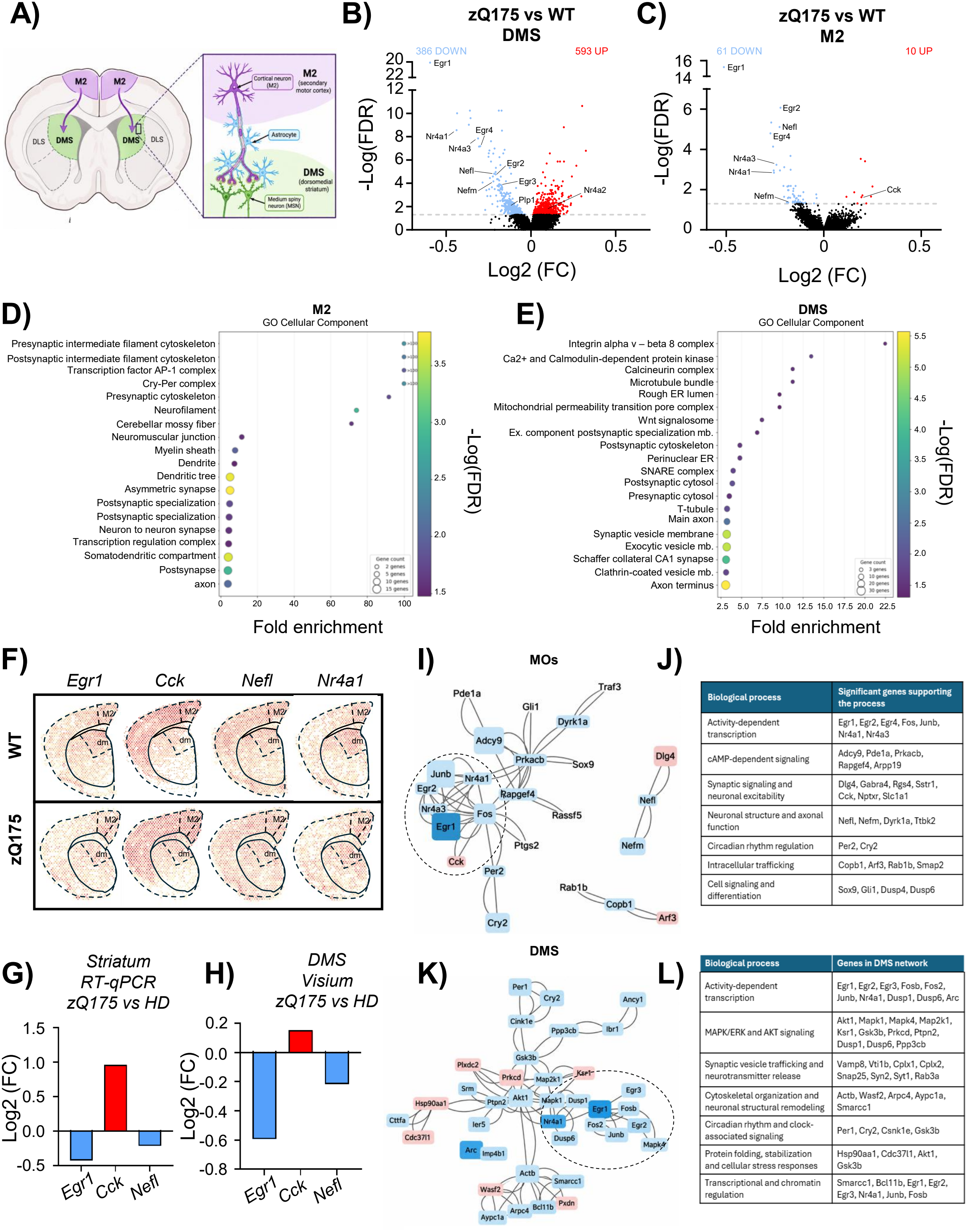
DMS and M2 share transcriptional alterations in activity dependent-transcription, axonal cytoskeletal/neurofilament programs, and synaptic dysfunction. **(A)** Schematic of M2-DMS projections. **(B, C)** Volcano plots of DEGs in the DMS and M2 in zQ175 compared to WT. **(D, E)** Gene Ontology cellular component analysis of DEGs from (B, C) in the M2 and DMS. **(F)** Egr1, Cck, Nefl, and Nr4a1 expression in WT and zQ175 slices. **(G, H)** Expression validation of Egr1, Cck and Nefl in striatum tissue via qPCR validation (G) (n=5 mice/genotype) and 10X Visium in the DMS (H). **(I)** Cytoscape network of the topmost dysregulated genes in the M2. (J) Gene Ontology biological process analyses of the topmost dysregulated genes in the M2. (K) Cytoscape network of the topmost dysregulated genes in the DMS. (L) Gene Ontology biological process analyses of the topmost dysregulated genes in the DMS.

DGE analyses from spatial transcriptomic studies revealed 596 up-regulated genes and 386 down-regulated genes in the DMS of zQ175 mice compared to WT, while the M2 showed 10 up-regulated genes and 61 down-regulated genes in zQ175 mice compared to WT (**Fig. 3B, C, Fig. S5A, B, Supplementary File 1**). Gene Ontology (GO) cellular component enrichment analysis in M2 revealed dysregulation of neuron structure related categories such as cytoskeleton, neurofilament, and myelin sheath (**Fig. 3D**) and GO molecular function analysis showed a significant enrichment in MAPK phosphatase and PKA kinase activity (**Fig. S5C**). In contrast, GO cellular component analysis in the DMS revealed changes in membrane signaling, synaptic organization, axonal structure, vesicle trafficking, and ER and mitochondrial compartments (**Fig. 3E**). GO molecular function analysis showed enrichment in calcium/calmodulin-dependent phosphatase activity and oxidative phosphorylation (**Fig. S5D**).

Interestingly, the immediate early gene Egr1 was the topmost down-regulated gene in both DMS and M2 along with Egr4 in zQ175 compared to WT (**Fig. 3B, C, F-H, Supplementary File 1**).

Downregulation of Egr1 was also present in the DLS (**Fig. S5E**) but not in CM/VS or CL/VS which presented distinct transcriptional alterations (**Fig. S5E-J**), showing again a dorsal-ventral differential gene dysregulation. Other immediate early genes like Nr4a1 and Nr4a3 transcription factors were also downregulated in DMS and M2 of zQ175 compared to WT (**Fig. 3B, C, F**).

Downregulation of these immediate early genes suggested a coordinated reduction in activity-dependent transcription across both regions. Downregulation of neurofilament Nefl, a component of the neuronal cytoskeleton that helps maintain axon caliber, was also found in both brain regions, which can be interpreted as a marker of reduced axonal maintenance (**Fig. 3B, C, F-H)**. In addition, shared alterations in cholecystokinin (CCK) signaling pathway were also found in both brain regions (**Fig. 3B, C, F-H**) and functionally linked to the Egr and Nr4a networks and biological processes (**Fig. 3I-L**). Overall, these changes indicated a shared attenuation of activity-dependent transcription between DMS and M2, accompanied by dysregulation of cytoskeletal organization, axonal trafficking and maintenance, and alterations in ER and mitochondrial homeostasis.

### GFAP^+^ astrocytes in the HD DMS support neuroprotection and regulate motivated behaviors

Astrogliosis can have protective or detrimental effects depending on the context of disease and local environment. Previous studies have shown that reactive astrocytes can preserve neural tissue and support axonal repair ^65, 66^, whereas inflammatory signals can induce astrocyte states that promote neuronal injury^38^. On the other hand, it is well established that fibrous astrocytes regulate myelin organization and axonal conduction and modulate a variety of behaviors ^46, 47, 67, 68, 69, 70, 71^. We next investigated whether GFAP^+^ astrocytes in the HD DMS protect local neural structures or contribute to pathology, and whether they influence HD-like behaviors. We employed an AAV approach to target and remove GFAP^+^ astrocytes in the DMS using a Cre-dependent diphtheria toxin A (DTA) expression in GFAP^+^ cells (**Fig 4A-C**). We bilaterally injected WT and zQ175 mice in the DMS with either GFAP^Cre^ (control groups) or GFAP^Cre^-DTA (astrocyte ablation groups) and assessed the effect in the number of GFAP^+^ cells in the injected area (**Fig. 4D, E, Fig. S6A, B**). We confirmed that mice injected with GFAP^Cre^-DTA presented a significant reduction in the number of GFAP^+^ cells in DMS compared to GFAP^Cre^ control mice (**Fig. 4D, E, F**). We also noticed that reduction of GFAP^+^ cells in the DMS was accompanied by a significant increase in GFAP^+^ cells in the c.c. adjacent to the site of injection (**Fig. 4D, G**).

**Figure 4.**
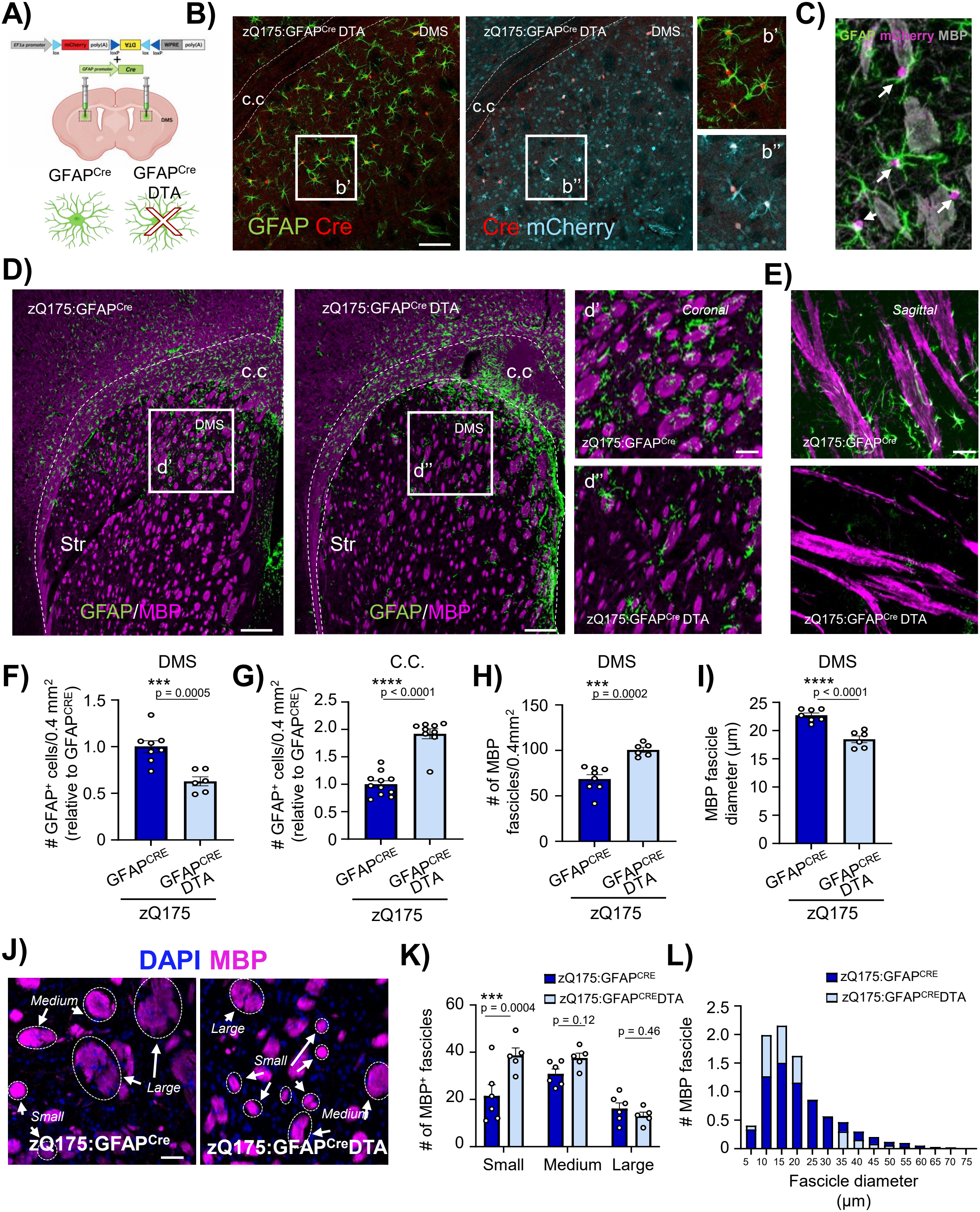
GFAP^+^ ablation in the dorsomedial striatum of HD mice disrupted dm-associated white matter fascicles organization. **(A)** Schematic of AAV intracranial injection scheme used for astrocyte ablation. **(B)** Representative images of GFAP, Cre, and mCherry immunostaining in in the DMS of GFAP^CRE^-DTA injected 18-month-old zQ175 mice. Scale Bar: 50 µm. Right panels are inlets representing b’ and b” sections. **(C)** Colocalization of GFAP and mCherry staining with MBP from B. **(D)** Representative coronal immunostaining of GFAP and MBP of GFAP^CRE^ and GFAP^CRE^-DTA injected zQ175 mice. Scale Bar: 500 µm. Rectangles represent the DMS shown in d’ and d”. Scale Bar: 100 µm. **(E)** Representative sagittal immunostaining of GFAP and MBP in GFAP^CRE^ and GFAP^CRE^-DTA injected zQ175 mice. Scale Bar: 50 µm. **(F, G)** Number of GFAP^+^ cells in the DMS (F) and C.C (G) in GFAP^CRE^ and GFAP^CRE^-DTA injected zQ175 mice, (n = 6-8 mice/group). **(H)** Number of WM (MBP) fascicle count and **(I)** WM fascicle diameter in the DMS GFAP^CRE^ and GFAP^CRE^-DTA injected zQ175 mice, (n = 6-8 mice/group). **(I)** GFAP^+^ cell counts in c.c. of (D) (n = 9-11 mice/group). Student’s t-test. **(J)** Representative images of coronal slices immunostained with MBPin the DMS of GFAP^CRE^ and GFAP^CRE^-DTA injected zQ175 mice. DAPI stains nuclei. **(K)** Quantification of the number of small (<20 μm), medium (21-35 μm), and large (>35 μm) WM fascicles shown in (J). **(K)** Histogram representing the size distribution of all fascicles (I). Error bars denote mean ± SEM. Unpaired T-test (F-I) and Two-way ANOVA with Tukey’s multiple comparisons (K). Only comparisons between groups are shown. All p values are shown; ***p < 0.001, ****p < 0.0001.

We next investigated whether removal of GFAP^+^ astrocytes in the DMS affected WM organization. MBP immunostaining revealed that zQ175 mice injected with GFAP^Cre^-DTA, but not WT mice, presented increased number of WM fascicles within the DMS compared to control mice and that the overall diameter of these fascicles decreased (**Fig. 4D, H, I, Fig. S6C, D**), although no significant changes were seen in the total striatum (**Fig. S6E**). Size categorization of WM fascicles (small <20 μm, medium 21-35 μm, and large >35 μm) confirmed a significant increase in the number of small fascicles in zQ175:GFAP^Cre^-DTA mice with a non-significant trend towards increased number of medium fascicles and decreased large fascicles (**Fig. 4J-L**). Given the role of callosal astrocytes in developmental axon guidance and tract organization ^69, 70, 71^, we also examined whether alterations in the c.c. WM accompanied the fascicle changes observed in the DMS of the zQ175:GFAP^Cre^-DTA mice. Although these mice showed a significant increase in GFAP⁺ astrocyte abundance in the c.c., callosal thickness did not differ between groups (**Fig. S6F, G**). Together, these findings suggested that DMS GFAP⁺ astrocytes contribute to the maintenance of WM fascicle architecture in HD through either bundling or compartmentalization.

We then explored whether GFAP^+^ astrocyte removal altered the HD-related neuropathology in the DMS. First, we assessed the abundance of the MSN marker DARPP32, the depletion of which is associated with alterations in neuronal transcription and decreased neuronal health in HD ^72^. zQ175:GFAP^Cre^-DTA mice presented a significant depletion in DARPP32 compared to zQ175:GFAP^Cre^ mice suggesting neuronal health worsening (**Fig. 5A, B**). On the contrary, no significant changes were seen in the amount of S100B^+^ astrocytes or Iba1^+^ microglia in zQ175:GFAP^Cre^-DTA mice compared with zQ175:GFAP^Cre^, which implies an overall absence of inflammatory effects after removing GFAP^+^ astrocytes (**Fig 5C-F**). We then assessed if GFAP^+^ astrocytes ablation also had an impact on mHTT aggregation. EM48^+^ mHTT puncta are typically excluded from axons^73^ and we have previously seen reduced mHTT aggregation within WM fascicles in the DMS of zQ175 mice compared to GM^43^. We found that zQ175:GFAP^Cre^-DTA mice showed a significant increase in the total (WM + GM) mHTT aggregate load in the DMS compared to zQ175:GFAP^Cre^ mice (**Fig. 5G, H**) that was attributed to a significant increase in the presence of EM48^+^ mHTT puncta inside WM fascicles, particularly inside large fascicles (**Fig. 5I-K**). These findings initially supported a neuroprotective role for GFAP^+^ astrocytes in HD-DMS, contributing to the maintenance of axonal fascicle architecture and neuronal integrity and limiting axonal mHTT aggregate accumulation.

**Figure 5.**
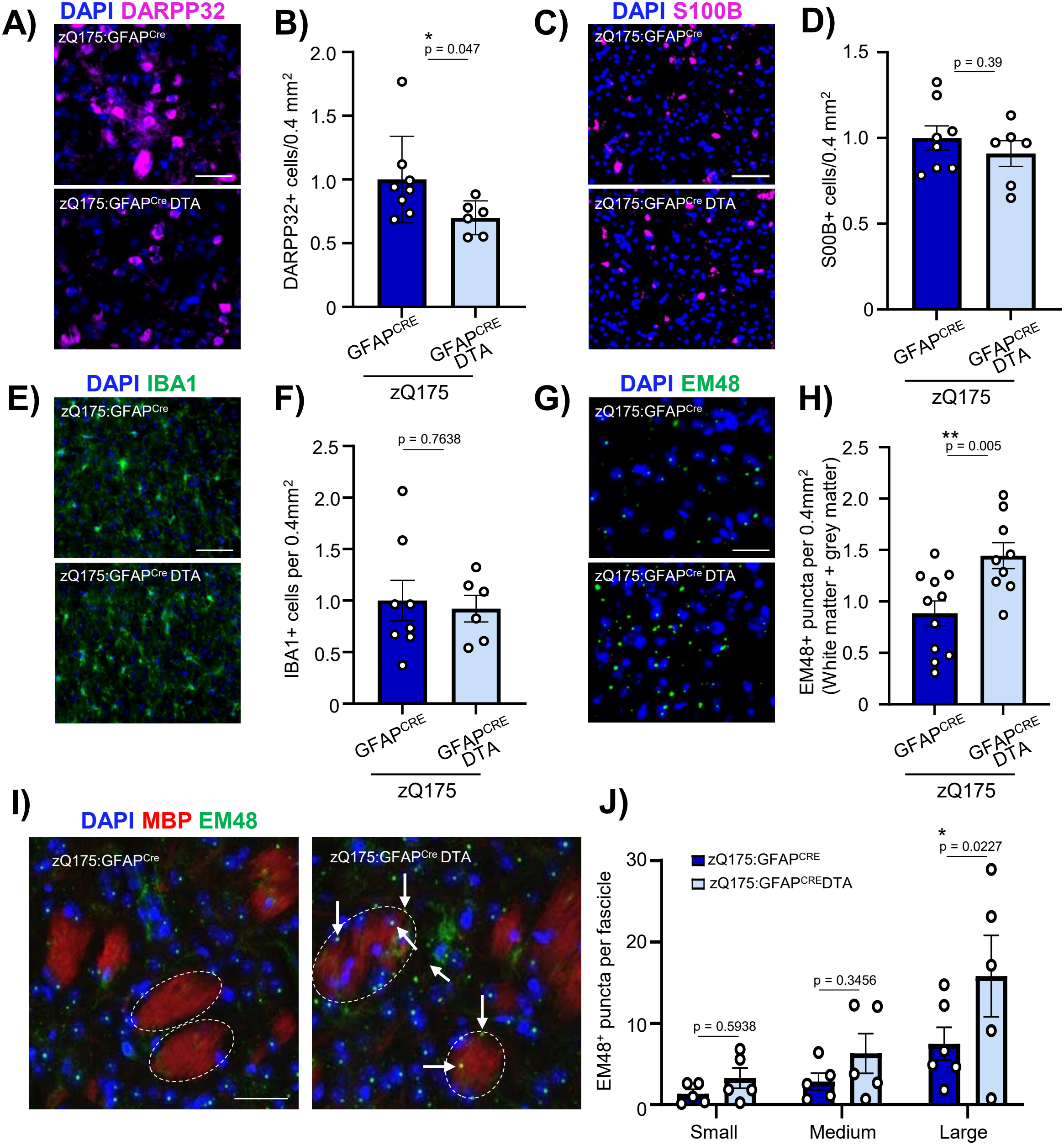
GFAP^+^ ablation in the dorsomedial striatum of zQ175 mice decreased DARPP-32 and enhanced axonal mHTT aggregation. (A, **B)** DARPP32 immunostaining (A) and quantification of DARPP32+ cells (B) in the DMS of GFAP^CRE^ and GFAP^CRE^-DTA injected zQ175 mice, (n = 6-8 mice/group). (**C, D**) S100B immunostaining (C) and quantification of S100B+ cells (D) in the DMS of GFAP^CRE^ and GFAP^CRE^-DTA injected zQ175 mice, (n = 6-8 mice/group). (**E, F**) Iba1 immunostaining (E) and quantification of Iba1+ cells (F) in the DMS of GFAP^CRE^ and GFAP^CRE^-DTA injected zQ175 mice, (n = 6-8 mice/group). **(G, H)** EM48 immunostaining (G) and quantification of EM48 puncta (H) in the DMS of GFAP^CRE^ and GFAP^CRE^-DTA injected zQ175 mice, (n = 9-11 mice/group). **(I, J)** MBP and EM48 immunostaining (I) and quantifications of the presence of EM48 puncta in MBP+ area (J). WM fascicles are outlined in white dotted circles. Arrows represent EM48 puncta colocalizing with WM fascicles. Quantifications of EM48 puncta are shown per fascicles size. Unpaired T-test in B, D, F and H. DAPI stains nuclei. Two-way ANOVA with Tukey’s multiple comparisons in J. Only comparisons between groups are shown. All p-values are shown; *p < 0.05, **p < 0.01. Error bars denote mean ± SEM.

M2 and the DMS contribute to the selection and execution of reward-guided actions, with DMS circuits also regulating the initiation of motivated behavior ^17, 74^. Importantly, motivational deficits are prominent nonmotor features of HD^7^ with recent evidence demonstrating early impairments in reward-directed motivation and cognitive function in zQ175 mice^75^. Astrocytes have likewise been implicated in behavioral regulation, as manipulating astrocytic signaling can alter reward motivation, anxiety, and depressive-like behaviors ^46, 48^. These findings, together with the structural and neuropathological changes following DMS GFAP^+^ astrocyte ablation, prompted us to assess whether GFAP^+^ astrocytes contribute to modulate behavior in WT and zQ175 mice.

We conducted a battery of behaviors including motor and anxiety-like behaviors (open field and light/dark box), cognitive behaviors (Y-maze), spontaneous behaviors (marble burying and burrowing) and reward-directed motivational behaviors (progressive ratio) (**Fig. 6A**). In the open field test, no significant differences were seen between WT and zQ175 controls in either time in the center or total traveled distance (**Fig. S7A, B**), which aligns with previous reports ^76^. Interestingly, GFAP astrocyte ablation slightly decreased time spent in the center and significantly decreased total distanced traveled for WT mice but not for zQ175 mice suggesting a potential motor deficit in WT:GFAP^Cre^-DTA mice. For the light-dark box test, as expected, all groups spent more time in the dark zone compared to the light zone, but no significant differences were seen between genotype or treatment in any of the parameters assessed for this task (**Fig. S7C-F**). Additionally, Y-maze test showed that both WT and zQ175 mice exhibited their natural tendency to explore the novel arm more than the familiar arm, and no changes were seen between genotypes, as previously reported ^77^, or treatment (**Fig. S7G-L**). Collectively, these results suggest that GFAP^+^ astrocytes do not participate in the regulation of these behaviors.

**Figure 6.**
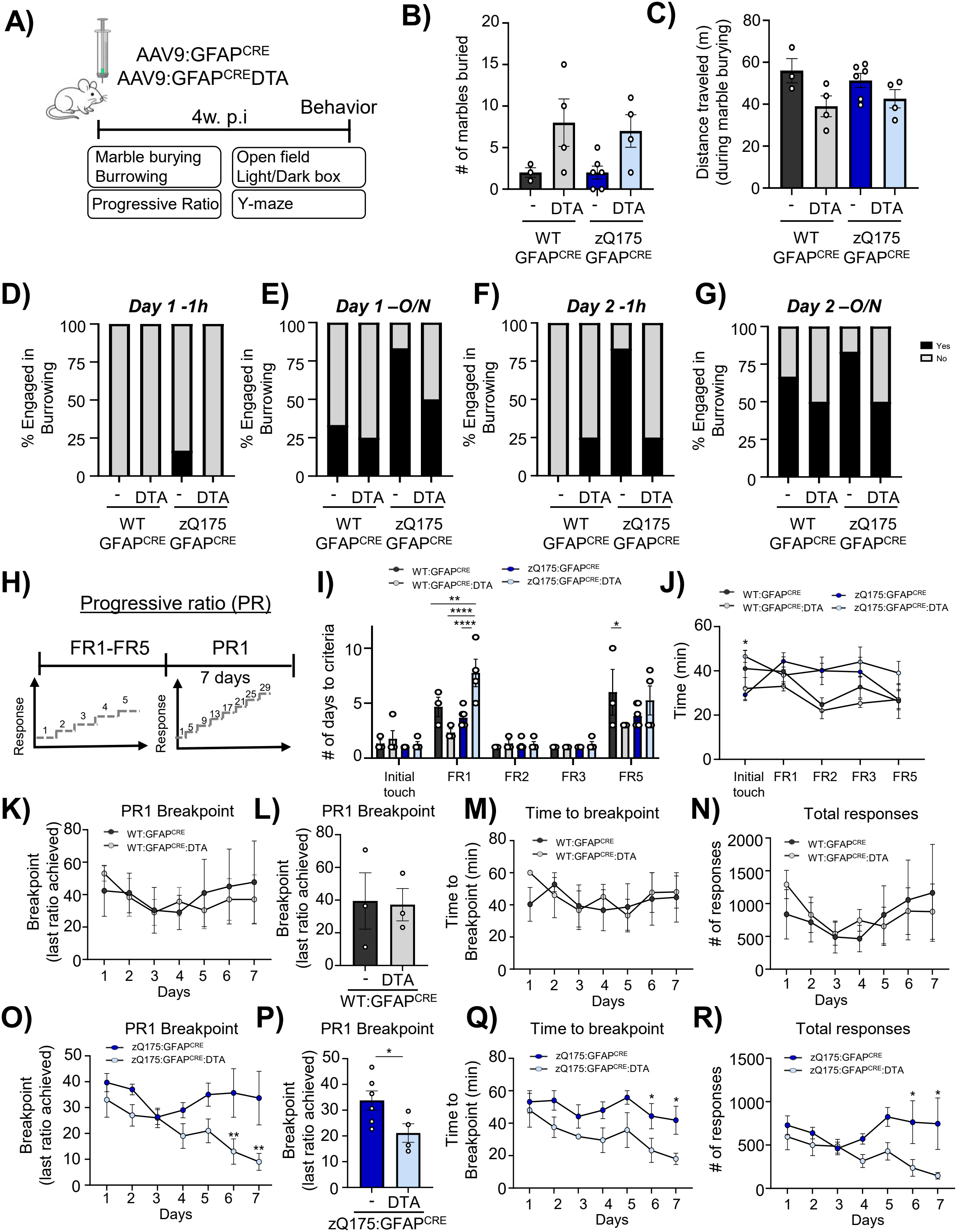
Ablation of GFAP^+^ astrocytes in the DMS produces divergent effects on spontaneous and reward-directed behaviors in zQ175 mice. **(A)** Schematic of timeline of AAV intracranial injection and behavior tests. **(B)** # of marbles buried and **(C)** total distance traveled during Marble Burying Test for WT and zQ175 injected with GFAP^CRE^ or GFAP^CRE^-DTA. One-way ANOVA with Tukey’s multiple comparisons. Only significant comparisons are shown. **(D-G)** Proportion of mice in each group that engaged in burrowing in the Burrowing Test for WT and zQ175 injected with GFAP^CRE^ or GFAP^CRE^-DTA (Yes = mice that removed ≥10% of the bedding from burrowing tube, No = mice removed <10% of the bedding from the burrowing tube) during two consecutive days of testing during the first hour and overnight (O/N). **(H-R)** Progressive Ratio Task for WT and zQ175 injected with GFAP^CRE^ or GFAP^CRE^-DTA; **(H)** Schematic of the two phases of the progressive ratio task: fixed ratio (FR) and progressive ratio (PR) phases representing the number of responses per phase; FR1: 1 response, FR2: 2 responses, FR 3: 3 responses, FR5: 5 responses. During PR phase, the number of responses increases by 4 in each trial. **(I)** # of days to reach criteria on each phase. **(J)** Average time to finish each phase during FR. **(K)** Breakpoint during PR for WT mice injected with GFAP^CRE^ or GFAP^CRE^-DTA. Two-way ANOVA with Tukey’s multiple comparisons. **(L)** Breakpoint average in WT mice injected with GFAP^CRE^ or GFAP^CRE^-DTA across all 7 days of PR. Student’s t-test. Only significant comparisons are shown. **(M)** Time to breakpoint in WT mice injected with GFAP^CRE^ or GFAP^CRE^-DTA. **(N)** Total number of responses per day during PR in WT mice injected with GFAP^CRE^ or GFAP^CRE^-DTA. Includes “correct” responses (touching the center illuminated window in the 5-window touchscreen operant chambers) + “blank” responses (touching any of the other 4 windows). Two-way ANOVA with Tukay’s multiple comparisons. Only significant comparisons are shown. **(O)** Breakpoint, **(P)** averaged breakpoint, **(Q)** time to breakpoint, and **(R)** total number of responses in zQ175 mice injected with GFAP^CRE^ or GFAP^CRE^-DTA. (n = 3-6 mice/group). #p < 0.1, *p < 0.05, **p < 0.01, ***p < 0.001, ****p < 0.0001. Error bars denote mean ± SEM.

We next sought to assess spontaneous and reward-directed behaviors, in which motivational processes play a more prominent role. Marble burying assessed spontaneous digging and repetitive behaviors, and although it has been traditionally considered an anxiety related test, more recent studies suggested that it quantifies innate digging-related activity and behavioral persistence in mice ^78, 79, 80^. In this test, both WT and zQ175 GFAP^Cre^-DTA groups tended to bury more marbles and travel slightly less distance, however these differences were not significant (**Fig. 6B, C**). We then tested burrowing which assessed innate/spontaneous motivation and goal-directed behavior in rodents by measuring the amount of bedding displaced from a bedding-filled tube ^78, 81^. We noticed that mice in all four groups presented different levels of engagement in the task. Therefore, we classified mice as either engaged (removing ≥10% of the bedding) or non-engaged (removing <10% of the bedding). This classification revealed genotype- and treatment-dependent differences. A consistently higher proportion of control zQ175 mice engaged in burrowing compared with the other groups, whereas GFAP^+^ astrocyte ablation reduced task engagement in zQ175 mice to levels observed in the WT groups (**Fig. 6D-G**). These results were intriguing since decreased burrowing has often been interpreted as a measure of behavioral dysfunction across neurological disease models. However, given the consistently higher burrowing engagement observed in control zQ175 mice compared with WT mice, and the fact that WT mice reached comparable levels of engagement by the second day of testing, the enhanced initial engagement in zQ175 mice was interpreted as a maladaptive alteration in the regulation of spontaneous behavior. Notably, this abnormal behavioral response was attenuated following GFAP^+^ astrocyte ablation, suggesting that these astrocytes may contribute to the dysregulation of this spontaneous behavior in HD mice.

To further investigate whether GFAP^+^ astrocyte ablation affects reward-directed behavior and motivation, we employed an operant progressive ratio (PR) task, which assesses the willingness of mice to exert increasing effort to obtain a food reward. In this paradigm, mice were trained to nose-poke a visual image to receive a reward, with the number of responses required progressively increasing during the PR phase. The highest response requirement completed to obtain a reward, known as the breakpoint, serves as an indicator of motivational drive and willingness to expend effort. Before progressing to the PR phase, mice underwent fixed-ratio (FR) training to establish the association between nose-poke responses and reward delivery (**Fig. 6H**). Although there were initial differences between the experimental groups in the number of days to reach criteria during FR1 and in the time spent in the task during the initial touch phase between zQ175:GFAP^Cre^-DTA mice and zQ175:GFAP^Cre^ mice, all mice demonstrated comparable progression through the FR2-FR5 training stages (**Fig. 6I, J**). During the PR phase, both WT:GFAP^Cre^ and WT:GFAP^Cre^-DTA showed a similar performance, and no significant differences were observed between them in their breakpoint, time spent in the task or number of responses (**Fig. 6K-N**). On the contrary, zQ175:GFAP^Cre^-DTA mice showed significantly lower break point by the end of the task period (day 6-7) than control zQ175:GFAP^Cre^, along with significantly lower time to breakpoint at days 6 and 7, and less total responses (**Fig. 6O-R**). Collectively, these findings indicated that zQ175:GFAP^Cre^-DTA mice disengaged from the task significantly earlier, often terminating their performance well before the 60-minute session limit, suggesting a reduced willingness to sustain effort for reward.

These findings suggest that GFAP^+^ astrocytes exert distinct, potentially opposing effects on behavioral regulation in zQ175 mice, contributing to abnormal engagement in spontaneous behaviors while supporting reward-directed motivation. Thus, GFAP^+^ astrocytes may play a dual role in HD-associated behavioral dysfunction, exacerbating certain behavioral abnormalities while exerting protective effects on others.

## Discussion

Astrocytes are a highly heterogeneous glial cell population, exhibiting distinct transcriptional states and functional properties depending on their anatomical location and the surrounding physiological or pathological environment^82^. Growing evidence supports an active role of astrocytes in modulating neurodegenerative processes^40, 83^, yet the mechanisms through which they respond to disease-associated changes in their local microenvironment and influence neuronal vulnerability remain incompletely understood. Here, we demonstrate that striatal astrocytes exhibit spatially distinct responses to the regional neuropathology characteristic of HD, especially those marked with GFAP, and that these represent a WM-like astrocytic population that play important roles in modulating disease-associated neuropathology, white matter alterations, and behavioral dysfunction.

Differential anatomical distribution of GFAP^+^ astrocytes has been reported across different regions of the healthy CNS in both white and grey matter, highlighting that GFAP^+^ astrocytes present intrinsic marked regional differences that can be influenced or exacerbated by the local tissue environment and pathophysiological context^84^. Previous studies of postmortem brain tissue from patients with HD demonstrated a progressive accumulation of GFAP^+^ astrocytes with increasing disease severity, particularly in the dorsal regions of the caudate nucleus, one of the brain regions most severely affected by HD^60^. Similarly, studies in several mouse models of HD have reported increased accumulation of GFAP^+^ astrocytes with disease progression in both the striatum and cortex of aged animals^43, 85, 86, 87^. Historically, increased GFAP expression has been widely regarded as a hallmark of reactive astrogliosis and a marker of neuropathology ^41, 57, 58^ but whether GFAP^+^ astrocytes play any direct role in modulating HD has remained unknown. The accumulation of GFAP^+^ astrocytes can be interpreted as increased astrocytic proliferation or as increased upregulation of this protein in existing astrocytes, marking a possible functional transitioning state. Recent snRNA-seq studies of the human HD striatum revealed substantial transcriptional heterogeneity among astrocytes, identifying up to six distinct astrocytic groups and allocating GFAP to one distinct astrocytic transcriptional population^56^. These findings challenged the traditional view of astrogliosis as a uniform response to neurodegeneration and implied the existence of distinct astrocytic subpopulations that may fulfill specialized and potentially divergent functions in the HD striatum. Our previous work provided further support for these findings, demonstrating that GFAP and S100B, another astrocytic marker associated with HD pathology, labeled distinct astrocytic populations, with minimal colocalization and different spatial distributions within the mouse HD striatum^43^. Here, we extended these observations by demonstrating that GFAP^+^ astrocytes preferentially accumulate in the aged DMS of two HD mouse models, zQ175 and BACHD, recapitulating the preferential accumulation observed in the dorsal caudate of HD patients ^60^. Notably, GFAP^+^ astrocytes exhibited a striking spatial association with WM fascicles, whereas S100B^+^ astrocytes displayed a predominant distribution throughout the surrounding gray matter^43^. These findings revealed a previously underappreciated spatial organization of distinct astrocytic populations within the HD striatum, suggesting that their localization to specific anatomical compartments may reflect specialized responses to disease-associated pathology.

GFAP is expressed by both protoplasmic (GM) and fibrous (WM) astrocytes^54^. Although these astrocytic populations may exhibit distinct morphological characteristics, the interpretation of GFAP immunoreactivity in histopathological studies has often relied on the anatomical location of the labeled cells to distinguish between them. Our observation that GFAP^+^ astrocytes in the DMS preferentially associate with WM fascicles suggests that these cells exhibit fibrous-like characteristics. The mouse striatum is predominantly a GM structure, but it also contains an extensive network of myelinated axonal bundles that traverse the striatal parenchyma, connecting cortical and subcortical regions. Unlike large, continuous WM tracts such as the c.c., mouse striatal WM is organized into discrete fascicles embedded within the surrounding GM and they are the homolog of the better-encapsulated primate internal capsule bundle. This distinctive anatomical organization creates localized WM microenvironments that may support astrocytic populations with specialized molecular and functional properties. Interestingly, the association of striatal GFAP^+^ astrocytes with WM fascicles was also observed in WT mice, albeit to a substantially lesser extent than in HD mice, suggesting that this spatial relationship may represent a physiological feature that becomes amplified under disease conditions. Consistent with this possibility, our spatial transcriptomic analyses of GFAP^+^ spots within the DMS, together with comparisons to previously characterized HD-associated and WM astrocyte gene signatures^44, 63^, revealed that GFAP-associated transcriptional profiles in HD mice share features with those of fibrous WM astrocytes. In contrast, GFAP^+^ regions in WT mice did not exhibit comparable enrichment of the HD-associated astrocyte signature, despite their anatomical association with WM fascicles. These findings suggest that, although GFAP^+^ astrocytes occupy similar anatomical compartments in WT and HD mice, they may exhibit distinct transcriptional states, with HD promoting a disease-associated molecular program characterized by fibrous-like features. This is also supported by a fibrous-like morphology seen in GFAP astrocytes in the HD DMS corresponding to elongated processes and reduced branches.

WM alterations have long been reported in patients with HD^29, 30, 31^. Interestingly, GFAP^+^ astrocytes associated with only a subset of WM fascicles within the DMS potentially associating with altered or degenerated traversing axons. The DMS receives extensive inputs from cortical and subcortical regions, including primary and secondary motor cortices (M1 and M2), somatosensory and prefrontal cortices, and thalamic nuclei ^88, 89, 90^. Tracing data from the Mouse Brain Atlas suggested that regions where GFAP^+^ astrocyte accumulate in HD are topographically connected with M2, whose axons traverse the DMS in route to other subcortical targets, while others terminate within the striatum^43^. Functionally, M2-DLS circuitry contributes to motor learning and coordination^90^, whereas M2-DMS connectivity has been implicated in goal-directed behavior, action selection, and motor planning ^17, 20, 22, 23^. Importantly, cortico-striatal connections involving premotor regions, broadly corresponding to rodent M2, exhibit early structural and functional abnormalities in HD patients, preceding clinical symptom onset^91, 92, 93, 94^. Similarly, M2-associated circuits are disrupted in HD mouse models^88^. Our AAV-GFP tracing experiments confirmed that GFAP^+^ astrocytes preferentially associate with M2-derived axons. Consistent with M2 circuit vulnerability, R6/1 mice exhibited reduced functional connectivity between M2 and the striatum and impaired striatal electrophysiological responses to optogenetic stimulation of M2 projections^90^. Moreover, chemogenetic inhibition of M2 in WT mice reproduces aspects of HD-associated responses to visual stimuli ^95^. Despite this evidence of M2 circuit dysfunction, our histopathological analyses revealed limited overt neuropathology in the M2 of aged zQ175 mice, apart from increased GFAP^+^ astrocyte accumulation in cortical layers L5-L6, which give rise to long-range cortical output including cortico-striatal projections ^96^. Spatial transcriptomic analyses of human HD frontal cortex have identified selective vulnerability of deep-layer excitatory neuronal populations, particularly L5-L6 near-projecting and L6b neurons, which exhibited substantial neuronal loss associated with extensive somatic HTT CAG-repeat expansion ^97^. Although these findings were not specific to M2, they highlight the vulnerability of deep-layer cortical neuronal populations in HD. In this context, our observation of increased GFAP^+^ astrocyte accumulation in L5-L6 of M2, despite limited overt neuropathology, raises the possibility that astrocytic changes in both deep layers of M2 and the DMS accompany dysfunction of cortical projection circuits.

Using 10x Genomics Visium spatial transcriptomics in zQ175 mice, we investigated subregional transcriptional differences within the HD striatum and compared these with changes in M2 to better understand the spatial distribution of GFAP^+^ astrocytes in the DMS and their association with M2-derived axons. Our analyses revealed more extensive transcriptional dysregulation in the DMS than in other striatal subregions, with transcriptional alterations consistent with those previously reported in the caudate of HD patients ^98, 99, 100, 101^. In contrast, M2 exhibited a more restricted transcriptional response to HD. Consistent with our findings, recent spatial transcriptomic analyses of R6/2 mice revealed more extensive transcriptional dysregulation in the striatum than in the cortex, particularly at advanced disease stages, despite early cortical molecular abnormalities ^102^. However, this study did not specifically examine subregional heterogeneity within either structure, potentially overlooking localized disease-associated changes. Importantly, our subregional analyses identified overlapping transcriptional alterations between M2 and the DMS, particularly in biological processes related to activity-dependent transcription, synaptic signaling, and axonal function exemplified by changes in Egr, Cck and Nr4a-related signaling. These findings are also supported by recent temporal sc-RNA-seq studies in zQ175 mice defining stage-specific signatures of cortico-striatal dysfunction ^103^. Altogether, our findings suggest that M2 and DMS share molecular alterations potentially reflecting dysfunction within interconnected cortico-striatal circuits, which may be linked to the accumulation of GFAP^+^ astrocytes along M2-derived axonal projections.

Early studies established a causal contribution of astrocytes to HD pathology by demonstrating that selective removal of mHTT from astrocytes in BACHD mice partially ameliorated HD-associated behavioral abnormalities^45^, whereas astrocyte-restricted expression of mHTT was sufficient to reproduce certain HD-like phenotypes ^60^. Subsequent transcriptomic studies have identified a distinct HD-associated astrocytic signature shared across mouse models and HD patients ^44^, suggesting that astrocytic dysfunction and disease-associated astrogliosis may be interconnected. These findings have motivated efforts to determine whether restoring or modulating astrocyte function can mitigate HD pathology. These strategies include transplantation of healthy glial progenitor cells ^104^, interventions targeting specific astrocytic pathways or restoring proteins involved in astrocyte homeostasis^105, 106, 107, 108^, and chemogenetic modulation of astrocytic signaling ^109^. These studies highlight the therapeutic potential of targeting astrocyte dysfunction in HD. However, whether GFAP^+^ astrocytes exert detrimental or neuroprotective functions in HD had not been previously explored.

We investigated the functional and neuropathological consequences of ablating GFAP^+^ astrocytes in the DMS using AAV-mediated delivery of a GFAP-Cre-dependent diphtheria toxin construct to selectively ablate these cells. Our findings revealed that GFAP^+^ astrocyte ablation in the DMS of zQ175 mice exacerbated striatal neuropathology, as evidenced by reduced DARPP-32 expression. We also found that, while mHTT aggregate load is lower in WM compared to GM, consistent with previous postmortem analyses of brains from HD^110, 111^, the ablation of GFAP+ also increased the accumulation of mHTT aggregates within axons in the DMS. These results imply a potential role for GFAP^+^ astrocytes in the regulation of mHTT subcellular accumulation. The presence of mHTT in axons impairs axonal trafficking sequestering components of trafficking machinery and leading to loss of mitochondrial motility and eventual mitochondrial dysfunction ^112, 113^. Thus, the exacerbated striatal neuropathology observed following GFAP^+^ astrocyte ablation may arise, at least in part, from increased axonal mHTT accumulation and subsequent disruption of axonal transport and mitochondrial function. Consistent with the observation of aggravated neuropathology upon GFAP^+^ astrocyte ablation, previous studies demonstrated that partial astrocyte ablation following brain stab injury reduced GFAP^+^ astrocyte accumulation and exacerbated neuronal loss ^114^, supporting a neuroprotective role for these cells under pathological conditions.

We previously reported alterations in striatal WM architecture in zQ175 mice, characterized by a trend toward an increased number of small fascicles and fewer medium- and large-sized fascicles compared to WT mice^43^. Interestingly, ablation of GFAP^+^ astrocytes exacerbated these alterations in WM architecture, further increasing the number of small WM fascicles. Previous studies have demonstrated that ablation of GFAP^+^ astrocytes in the adult mouse spinal cord causes rapid disruption of myelin integrity and localized demyelination, accompanied by reduced oligodendrocyte survival ^67^. However, we did not observe changes in MBP immunoreactivity that would suggest substantial myelin loss. Alternatively, fibrous astrocytes have been implicated in the organization of WM tracts during development, particularly in the c.c. ^69, 115^, although their contribution to maintaining WM architecture in the adult brain remains poorly understood. Our findings suggest that GFAP^+^ astrocytes also contribute to the structural organization of WM fascicles in the adult DMS. However, whether these alterations result directly from the loss of DMS fibrous-like GFAP^+^ astrocytes or are influenced by changes in astrocytic populations in the c.c. remains unclear. Further studies will be necessary to determine the mechanisms through which DMS GFAP^+^ astrocytes contribute to maintain WM tract organization and integrity in HD.

To investigate the behavioral consequences of GFAP^+^ astrocyte depletion in the DMS, we subjected zQ175 mice to a battery of behavioral tests and compared their performance with that of control zQ175 and WT mice. Interestingly, GFAP^+^ astrocyte ablation produced contrasting effects on distinct behavioral domains, exacerbating deficits in reward-directed motivation, as assessed by the progressive ratio task, while attenuating the elevated engagement in spontaneous motivated burrowing behavior observed in zQ175 mice. These findings suggest that GFAP^+^ astrocytes may differentially regulate reward-directed and spontaneous behaviors. Consistent with a role for DMS astrocytes in behavioral regulation, previous studies demonstrated that neuroinflammation in the posterior DMS promotes excessive goal-directed action control, whereas chemogenetic manipulation of astrocytic Gi signaling using hM4Di DREADDs disrupted this behavioral process ^49^. Although these behavioral paradigms assess distinct processes, they highlight the contribution of DMS astrocytes to the regulation of motivated behaviors. Interestingly, WM integrity has also been associated with motivational and neuropsychiatric functions. Diffusion tensor imaging (DTI) studies in healthy individuals have identified associations between white matter microstructure in pathways connecting regions involved in reward processing and emotional regulation and individual differences in motivation to seek novel and rewarding experiences ^116^. Similarly, alterations in WM integrity within the anterior limb of the internal capsule have been associated with depressive symptom severity ^117^. More recently, reduced motivation in children living with HIV was associated with alterations in fronto-striatal WM microstructure ^118^. Together, these observations raise the possibility that the behavioral consequences of GFAP^+^ astrocyte ablation in zQ175 mice may be related, at least in part, to the alterations in WM fascicle organization observed in the DMS. However, whether these behavioral effects arise from changes in WM architecture, disruption of other GFAP astrocyte functions independent of WM, or a combination of both remains to be determined.

## Materials and Methods

### Mouse Lines

We used the heterozygous zQ175 knock-in mouse model knock-in mouse model obtained from Jackson Labs (Stock No. 027410; Bar Harbor, ME, USA) maintained in a C57BL/6J background ^119^. We also used BACHD mice that were maintained by breeding with FvB/NJ mice (The Jackson Laboratory)^120^. We used aged animals that ranged 16-20 months because accumulation of GFAP+ astrocytes in the striatum of HD mouse models occurs more pronouncedly in aged animals^43^. All studies included balanced groups of males and females. All animal care and sacrifice procedures were approved by the University of Minnesota Institutional Animal Care and Use Committee (IACUC) in compliance with the National Institutes of Health guidelines for the care and use of laboratory animals under the approved animal protocol 2605-43924A.

### Immunofluorescence

Mice were anesthetized with Avertin (250 mg/kg Tribromoethanol) and perfused intracardially with tris-buffered saline (TBS) (25 mM Tris-base, 135 mM NaCl, 3 mM KCl, pH 7.6) supplemented with 7.5 mM heparin. Brains were dissected, fixed with 4% PFA in TBS at 4°C for 4-5 days, cryoprotected with 30% sucrose in TBS for 4-5 days and embedded in a 2:1 mixture of 30% sucrose in TBS:OCT (Tissue-Tek), as previously described^121^. Brains were cryo-sectioned into 16 µm-thick coronal or sagittal sections and stored in a 50:50 Glycerol-TBS solution. Slices were washed and permeabilized in TBS with 0.3% Triton X-100 (TBST). Three slices per mouse were used per experiment. Slices were blocked in 5% normal goat serum (NGS) in TBST or in 5% bovine serum albumin in PBST for goat antibodies for 1h at room temperature. Primary antibodies were diluted in 5% NGS-TBST or 5 % BSA-PBST and slices were incubated in primary antibody solution at 4°C overnight. Secondary Alexa-fluorophore-conjugated antibodies (Invitrogen) were added (1:200 in TBST with 5 %NGS or PBST with 5% BSA) for 1h at room temperature. Slices were mounted in ProLong Gold Antifade with DAPI (Invitrogen). Primary antibodies and the dilutions used are as follows: GFAP (chicken, MilliporeSigma AB5541, 1:2000), MBP (rabbit, Proteintech 10458-1-AP, 1:2000), GFP (chicken, Abcam AB13970, 1:1000), CRE (rabbit, Cell Signaling Technology 15036S,1:200), mCherry (rat, Invitrogen M11217, 1:500), DARPP32 (rat, R&D Systems, 10458-1-AP, 1:1000), S100B (rabbit, Abcam ab41548, 1:500), IBA1 (goat, Fujifilm Wako 011-27991, 1:500), EM48 (mouse, MilliporeSigma MAB5374, 1:500), OLIG2 (goat, R&D Systems AF2418, 1:500), NeuN (mouse, MilliporeSigma MAB377, 1:1000).

### Imaging and Image Analysis

Imaging and analyses were performed as previously described^43^. Images were acquired on an epi-fluorescent microscope (Echo Revolve) or a confocal microscope (Stellaris, Leica). On the Echo Revolve, 1.25x images have a 0.4467 pixel/µm resolution, 10x images have a 3.569 pixel/µm resolution, and 20x images have a 7.1 pixel/µm resolution. All Echo images have a 2732 × 1948 pixel size. Confocal scans were taken on Leica LAS-X image software with a 63x (NA 1.4) lens. Images of the entire slice were taken with a 1.25x lens using the Echo Revolve. For each brain slice, images were taken in each striatal subregion, DMS, DLS, and CMS, and quantifications from the three images was averaged. Images from each region were taken without overlap. For each mouse, 3 brain slices per mouse were averaged together. Images were analyzed with FIJI.

### Cell Counting

Cell counting GFAP+ cells, DARPP32+ cells, IBA1+ cells, and NeuN+ cells were counted manually with Multi-point tool on FIJI. Epifluorescent images with no z-dimension were used. Cells on the border of images were also counted. All images used for quantifications were taken using the same area per image (0.4 mm^2^).

### White matter analysis

Counting of MBP+ fascicles was conducted manually with Multi-point tool on FIJI. Epifluorescent images with no z-dimension were used. Fascicles on the border of images were also included in the analyses. All images used for quantifications were taken using the same area per image (0.4 mm^2^). To measure MBP fascicle size, diameter of each fascicle was measured manually using the Straight Line Tool in FIJI. Small, medium, and large sizes were categorized based on the distribution of all fascicles.

### EM48 puncta analysis

To analyze EM48 puncta images were converted to 8-bit using FIJI and the threshold was set to 40 and 255 with the dark background option checked. The Analyze Particles function, with particle size (pixel^2^) set to 0-10, was used to count total EM48 puncta per image. To measure EM48 puncta within fascicles, MBP images were converted to 8-bit and threshold was set to 21 and 255, and Fill Holes function was used. Every fascicle in the image was selected and saved to ROI manager then renamed as numbers. Measure function was used to get size in area (µm^2^) of each fascicle. In separate spreadsheet, fascicles were sorted into small, medium, and large based on parameters defined in previous white matter analysis. EM48 images were then thresholded to same previous settings. In ROI manager, only fascicles categorized as small were selected. These selected ROIs were opened on the EM48 images using the OR (Combine) function. Clear Outside function was used to remove puncta outside of the selected MBP ROIs. Analyze Particles function was used to count remaining EM48 puncta. Steps were repeated for medium fascicles separately and then for large fascicles.

### AAV Intracranial Injections

AAV2-hsyn-eGFP expressing rGFP under the human synapsin promoter (Addgene #50465) was injected in the M2. AAV5-GFAP-Cre-WPRE-hGH expressing Cre under the human GFAP promoter (Addgene #105550) and AAV5-mCherry-flex-dtA (Addgene #58536) were injected into the DMS. Mice were anesthetized using gaseous isoflurane (up to 5%) and maintained on a heating pad at 37°C. Injections were performed using a Stoelting digital mouse stereotaxic instrument (Stoelting Co., Wood Dale, IL, USA). Burr holes were drilled into the skull at injection sites and virus was administered using a Hamilton syringe (33G, 1” needle, point type 2) at +0.6 A/P, ±1.45 M/L, -2.9 D/V relative to bregma for DMS and at +2.46 A/P, ±1.0 M/L, -2.0 D/V relative to bregma for M2 . Total injection volume of virus was 0.5 uL injected at 0.1 µl/min). Incision was sutured and sutures were removed 8-10 days post injection. Carprofen (20 mg/kg) was administered for analgesia prior to surgery and for 3 consecutive days post-surgery. All analyses were conducted at least 4 weeks post-injection.

### Spatial Transcriptomics

#### Data generation and preprocessing

We profiled spatial gene expression in four coronal brain sections, two from zQ175 mice and two from C57BL/6J mice, using 10x Genomics Visium Spatial Gene Expression (Visium Spatial for FFPE Gene Expression Kit, Mouse Transcriptome, 4 rxns). Paired-end FASTQ files were processed with Space Ranger v2.1.0 (10x Genomics) using default parameters. Reads were aligned to the mouse reference genome (refdata-gex-mm10-2020-A). The resulting cloupe files were imported into Loupe Browser v8 (10x Genomics) to assess data quality and marker-gene expression. In Loupe Browser, we manually annotated five regions of interest using marker-gene expression and anatomical landmarks: the dorsomedial striatum (DMS), dorsolateral striatum (DLS), centromedial/ventral striatum (CM/VS), centrolateral/ventral striatum (CL/VS), and secondary motor cortex (M2).

#### Data processing and integration

Each sample’s filtered feature–barcode matrix was imported into R v4.4.0 with the Load10X_Spatial function of Seurat v5.1.0^122^. Spatial counts were normalized and variance-stabilized with SCTransform^123, 124^. For exploratory quality assessment, each sample was then analyzed by principal component analysis (PCA), graph-based clustering, and uniform manifold approximation and projection (UMAP)^125^. Samples were labeled by genotype (WT: A1 and C1; HD: B1 and D1) and merged into one Seurat object, with sample-specific prefixes added to spot barcodes. The merged data were normalized with NormalizeData. Variable features were selected from the count layers using SelectIntegrationFeatures5 (method = "sct"). The data were then scaled and reduced by PCA. To correct for sample effects, PCA embeddings were integrated with Harmony v2.0.5^126^ through Seurat’s IntegrateLayers framework. The first 30 Harmony dimensions were used to compute an integrated UMAP embedding for visualization. Spots with astrocyte-like expression profiles were identified by reference-based annotation with SingleR v2.6.0^61^. Broad cell-type labels came from DropViz metacell expression profiles^62^. Finer astrocyte labels came from the astrocyte populations defined by Bocchi et al. (2025)^63^. A Visium spot can capture transcripts from several cells, so these labels describe spot-level expression profiles rather than definitive assignments of individual cell types.

#### Differential gene-expression analysis

Differential expression was tested at the spot level, with spots as the unit of analysis. Regional expression patterns were characterized within each sample using two sets of comparisons: each region against all other annotated regions combined, and every pairwise comparison among the five regions. Genotype-associated differences were tested by comparing HD and WT spots within each annotated region in the merged dataset. All tests were run on SCTransform-normalized expression values with the Wilcoxon rank-sum test. In Seurat, FindMarkers was used for specified contrasts and FindAllMarkersfor one-versus-all comparisons. To check consistency across implementations, the merged object was also converted to a SingleCellExperiment object (SingleCellExperiment v1.26.0)^127^, and the analyses were repeated with runDEAnalysis in singleCellTK v2.14.0^128^ using the Wilcoxon methods. Genes with an adjusted P < 0.05 were considered differentially expressed.

#### Gfap co-expression analysis

*Gfap* co-expression signatures were identified with COTAN v2.9.6^129^. COTAN measures gene–gene association from the co-occurrence of zero and nonzero UMI counts across spots. For each gene pair, it builds a generalized contingency table and computes a COEX coefficient. This coefficient is the deviation of the observed co-occurrence from the value a fitted count model expects under independence. WT and HD DM spots were analyzed separately (pooled across the two samples per genotype), starting from raw UMI counts. For each genotype, a COTAN object was created with automaticCOTANObjectCreation, with Visium as the sequencing method. This function also performed model estimation and genome-wide COEX calculation, using eight CPU cores and default parameters otherwise. With *Gfap* as the query gene, all other genes were ranked by their signed COEX coefficient with *Gfap*. The 100 top-ranked genes made up the WT- and HD-derived *Gfap* co-expression signatures. Each signature was scored across all spots in the merged dataset with Seurat’s AddModuleScore (assay = “sct”). For each spot, this function subtracts the average expression of an expression-matched control gene set from the average expression of the signature genes. Spatial distributions of the module scores were plotted with SpatialFeaturePlot. Scores were interpreted as relative signature expression, not as direct evidence of pathway activation or regulatory interactions.

#### Functional enrichment analysis

Differentially expressed genes and the *Gfap* co-expression signatures were tested for functional enrichment with gprofiler2 v0.2.4^130^, using *Mus musculus* as the organism and default parameters. Heatmaps were drawn with pheatmap v1.0.13. Other plots were made with ggplot2 v4.0.3 and Seurat.

### RNA Extraction and RT-qPCR

RNA was extracted from mouse striatal tissues using the RNeasy extraction kit (Qiagen). cDNA was prepared using the Superscript III First Strand Synthesis System (Invitrogen). SYBR green-based qPCR was performed using qPCRBIO SyGreen Blue Mix Lo-ROX (PCR Biosystems) using the LightCycler 480 (Roche). Samples were run in triplicate and normalized to GAPDH. The following primers were used: Gapdh forward 5’-AACTTTGGCATTGTGGAAGG-3’ and reverse 5’-ACACATTGGGGGTAGGAACA-3’, Egr1 forward 5’-GCACCTGACCACAGAGTCCTT-3’ and reverse 5’-GAAGCGGCCAGTATAGGTGA-3’, Cck forward 5’-GGATGGTGACCTCTGGTTGG-3’ and reverse 5’-CAGACAGGTCGACAAGCCAT-3’, Nefl forward 5’-AGTTCGTTCGGCTACGATCC-3’ and reverse 5’-TGGGCATCAAAGAGCCAGAG-3’.

### Behavioral analyses

#### Marble Burying Test

Mice were habituated in the testing room for 15-30 mins. Activity bins were filled with 3cm of packed down corn cob bedding. 20 glass marbles (15 mm diameter) were spread evenly in 4x5 grid pattern on top of bedding. Mice were placed in corner of the bin away from the marbles and allowed to freely explore for 30 minutes. Corn cob bedding was discarded, and bin was cleaned with 70% ethanol between mice. Number of marbles buried (at least ½ covered with bedding) and total distance traveled were measured. Behavior was recorded using ANYmaze software (Stoelting Co., Wood Dale, IL, USA).

#### Open Field Test

Mice were habituated in the testing room for 15-30 mins. Mice were placed in open field activity chamber (20”x20”x10”) and allowed to explore freely for 30 min. Activity chamber was cleaned with 70% ethanol between mice. Time in center and total distance traveled were recorded.

Behavior was recorded using ANYmaze software (Stoelting Co., Wood Dale, IL, USA).

#### Light-Dark Box Test

Mice were habituated in the testing room for 15-30 mins while setting up the apparatus. Light side of testing box was set to 100-200 lux and dark side was covered with lid, to be at about 10 lux. Mice were placed in the dark side of the box and allowed to explore both sides freely for 15 minutes. Box was cleaned with 70% ethanol between mice. Time in dark and light zone, transitions between zones, and latency to first dark zone entry were recorded. Behavior was recorded using ANY-maze software (Stoelting Co., Wood Dale, IL, USA).

#### Burrowing Test

Enviro-Dri bedding was removed from cage prior to testing. Burrowing tubes were filled with cellulose bedding, packed and levelled so that bedding is not loose and falling out but not too tightly compact. Weight of tube and bedding were recorded and placed into cage. Tube and remaining bedding in tube were weighed 2 hours later and placed back into cage. Tube and bedding were weighed again the following morning. Tube was emptied and refilled with fresh cellulose bedding. Cellulose bedding in cage was completely removed. Steps were repeated for a second day of testing.

#### Y-Maze: Novel Arm Recognition Test

Mice were habituated in the testing room for 15-30 mins while setting up the apparatus. One arm was blocked off, and the animal was then placed in the start arm of the maze and allowed to freely explore the two open arms for 10 minutes. After 30-minute interval, animal is allowed to explore all three arms for 5 minutes. Maze was cleaned with 70% ethanol between mice.

Number of arm entries and time in each arm was recorded. Behavior was recorded using ANY-maze software (Stoelting Co., Wood Dale, IL, USA).

#### Progressive Ratio Test

Animals were restricted to 85-90% of their free-feeding weight prior to testing and were acclimated to the liquid food reward (50% Strawberry ensure diluted in water) in the home cage for 3 days prior to operant testing. Operant testing was conducted in commercially available touchscreen operant chambers (Lafayette Instrument Company, LLC, Lafayette, IN) which consisted of a trapezoidal arena with a liquid food hopper on one side of the area and a touchscreen monitor with a 5-window mask on the other. Each stage of testing was automatically controlled and responding recorded using ABETII software. Testing was done during the light portion of the animal’s light-dark cycle, individual mice were tested in the same apparatus each day, and chambers were cleaned with 70% ethanol between sessions. Operant testing procedures were similar to previously published methods^131, 132^. Testing began with an “initial touch” stage where mice were trained to associate visual stimulus presentation and subsequent offset with reward delivery in daily 1-hour sessions. For each session, trials began with the presentation of a visual image (white square) in the center window of the mask. If mice touched the image within 30 seconds, a reward (60 µl) was delivered along with a 1 second audio tone (3 kHz). Alternatively, if mice failed to touch the image within 30 seconds, a smaller reward (20 µl) was delivered along with the 1 second audio tone. Reward delivery was signaled by the illumination of the liquid food hopper and a 5 second intertrial interval (ITI) was implemented after reward retrieval before the start of the next trial. Criteria for advancement was the completion of 30 trials within 1 hour. After this stage, fixed ratio (FR) training began where reward delivery was contingent upon successful touch of the visual image. Mice were initially trained on a fixed ratio 1 (FR1) schedule of reinforcement in daily 1 hour session where the image had to be touched one time for each liquid reward (20 µl). Reward presentation was accompanied by a 1 second tone (3 kHz) and illumination of the food hopper and a 4.5 second ITI occurred between reward retrieval and the start of the next trial. Mice that completed 30 trials within 1 hour were advanced to subsequent stages where the response requirement was increased to FR2, then FR3, and then FR5. For these stages, each correct response made prior to ratio completion was accompanied by a short ‘chirp’ tone (10 ms, 3kHz), while the standard 1 second tone (3 kHz) occurred after successful completion of the ratio. Criteria was the same as FR1 except for the FR5 stage, where mice needed to complete 30 trials within 1 hour for 3 consecutive days and have a 2:1 ratio of target:blank window responses before advancing to the progressive ratio (PR) stage. For PR testing the responses required to obtain reward was progressively increased by 4 responses each trial (i.e., 1, 5, 9, 13, 17, etc.). Similar to FR sessions, in PR sessions each response made prior to ratio completion was accompanied by a short ‘chirp’ tone (10 ms, 3kHz), while the standard 1 second tone (3 kHz) occurred after successful completion of the ratio. Sessions ended after 5 minutes without responding or after 1 hour, whichever came first. The last response ratio completed prior to the end of the session was considered the breakpoint and used as a measure of the relative motivation to obtain a reward. Mice were assessed on the PR schedule for a total of 7 days.

## Funding

Preparation of this manuscript was funded by the National Institute of Neurological Disorders and Stroke (R21NS136971 and R01NS110694) to RG-P. AM was supported by the National Institute of Neurological Disorders and Stroke through the Postbaccalaureate Research Program R25 DA057802.

## Acknowledgments

We thank Dr. Ezquiel Marron Fernandez Velasco and the University of Minnesota Viral Vector and Cloning Core for their assistance in producing the AAV used in this study. We thank the University of Minnesota Mouse Behavior Core for resource access and technical support. We thank Collen Forster and the Bionet Histology Research Laboratory at University of Laboratory for their assistance with preparing histological samples for spatial transcriptomics. We thank Fernanda Rodriguez and Spatialomics and spatial biology core at the University of Minnesota for the support executing spatial transcriptomic experiments. This work was supported in part by the resources and staff at the University of Minnesota University Imaging Centers (UIC; SCR_020997).

## Author contributions

Conceptualization—RG-P; Methodology—AM, TGB, RP, MH, ER, LK, EL, MG; Formal analysis— AM, TGB, RP, YZ; Investigation, RG-P, AM, TGB, RP, MH, ER, LK, EL; Writing—original draft presentation, AM; writing—review and editing, RG-P, AM; Funding acquisition—RG-P. All authors have read and agreed to the published version of the manuscript.

## Competing interests

The authors declare no competing interests.

## Institutional Review Board Statement

All animal work was conducted according to procedures approved by the University of Minnesota Institutional Animal Care and Use Committee (IACUC) in compliance with the National Institute of Health guidelines for the care and use of laboratory animals under the approved animal protocol 2605-43924A.

## Data availability

All data generated in this study is presented in the current manuscript. Large datasets have been deposited in the following publicly available repositories: RNA-seq (data will be available upon request until peer review). Data is available upon request from the corresponding author.

## Supplementary Figure legends

**Supplementary Figure 1. WM fascicles associated with GFAP+ astrocytes are larger than GFAP- fascicles, and their size is reduced in zQ175 mice. (A)** Representative immunofluorescence images showing GFAP, MBP in coronal sections from 18-month-old WT and zQ175 mice. DAPI stains nuclei. Scale bar is 50 µm. White dotted circles indicate GFP^+^GFAP^+^ fascicles. Yellow dotted circles indicate GFP^-^GFAP^-^ fascicles. **(B-C)** Comparisons of GFAP^+^ and GFAP^-^ WM cross-sectional area (μm^2^) in the DMS of WT (B) and zQ175 (C) mice at 18 months, (n = 5 mice/genotype). Paired t test. **(D)** GFAP^+^ WM cross-sectional area in the DMS in WT and zQ175 mice at 18 months, (n = 5 mice/genotype). Unpaired t test. *p<0.05, **p<0.01, ****p<0.0001.

**Supplementary Figure 2. Abundance of Olig2+ cells does not change across striatum regions in WT and zQ175 mice. (A)** Representative Olig2 immunostaining in the DMS, CM/VS, and CL/VS regions of the striatum in 18-month-old WT and zQ175 mice. Scale bar is 50 µm. **(B-C)** Olig2^+^ cell number per 0.34 mm^2^ in whole striatum (B) and in striatal regions (C) (n = 4-5 mice/genotype). Number of cells in the whole striatum is calculated as the average of all four regions. **(D)** Representative immunostaining for MBP and Olig2 in WT and zQ175 mice at 18 months old. **(E)** Number of Olig2^+^ cells in WM of the DMS in 18-month WT and zQ175 mice, (n = 4-5 mice/genotype). Error bars denote mean ± SEM. Unpaired t test in B and E, Two way ANOVA in C (interaction: F=0.3303, df=3; striatal region: F=4.462, df=3; genotype: F=6.138, df=1) with Sidak’s multiple comparisons (WT dm v. zQ175 dm p=0.6379, WT dl v. zQ175 dl p=0.8393, WT cm v. zQ175 cm p=0.1869, WT cl v. zQ175 cl p=0.9145) and Tukey’s multiple comparisons (WT dm v. 63 WT dl p=0.4123, WT dm v. WT cm p=0.9047, WT dm v. WT cl p=0.1998, WT dl v. WT cm p=0.8097, WT dl v. WT cl p=0.9659, WT cm v. WT cl p=0.5360, zQ175 dm v. zQ175 dl p=0.3368, zQ175 dm v. zQ175 cm p=0.9987, zQ175 dm v. zQ175 cl p=0.1255, zQ175 dl v. zQ175 cm p=0.2652, zQ175 dl v. zQ175 cl p=0.9388, zQ175 cm v. zQ175 cl p=0.0923)].

**Supplementary Figure 3. M2 axon tracing using AAV2-hSyn-GFP showed association of GFP+ axons with GFAP astrocytes in the DMS. (A)** Schematic of injection location into M2 from Allen Brain Atlas. Representative immunostaining of GFP and MBP in zQ175 mouse that received AAV2-hSyn-EGFP injection in consecutive coronal sections. **(B)** Representative immunostaining of GFP+ neurons in M2 (top panel), GFP+ axons in c.c. (middle panel), and GFP+ WM fascicles in the DMS (bottom panel) of injected mice from A. White dotted lines represent c.c. (middle panel). White dotted circles represent GFP^+^ fascicles (bottom panel). **(C, D)** Representative immunostaining of GFP, MBP, and GFAP of AAV2-hSyn-EGFP injected mice. White arrows indicate GFP^+^ fascicles. Yellow arrows represent GFP- fascicles.

**Supplementary Figure 4. Neuropathological analyses in the M2 of old zQ175 mice only revealed enhanced GFAP+ astrocytes in deep cortical layers. (A, B)** Immunofluorescence of NeuN in the M2 of 18-month WT and zQ175 mice, scale bar is 100 µm (A) and quantification of number of NeuN^+^ cells per 0.4 mm^2^ (B), (n = 5 mice/genotype) **(C, D)** Immunofluorescence of Iba1 in the M2 of 18-month WT and zQ175 mice, scale bar is 50 µm (C) and quantification of number of Iba1^+^ cells per 0.34 mm^2^ in the M2 of 18-month WT and zQ175 mice, (n = 5 mice/genotype) (D). **(E, F)** Immunofluorescence of EM48 in the M1 and M2 of 18-month zQ175 mice, scale bar is 50 µm (E) and quantification ofEM48 puncta per 0.34 mm^2^ in the M1 and M2 of 18-month zQ175 mice, (n = 5 mice/region) (F). **(G)** Immunofluorescence of GFAP in the M2 of 18-month WT and zQ175 mice. Approximate cortical layer is shown. Scale bar is 50 µm. **(H)** Number of GFAP^+^ cells per 0.34 mm^2^ in layers 1-3 and layers 5-6 of the M2 in 18-month WT and zQ175 mice (n = 4-5 mice/genotype). [Error bars denote mean ± SEM. Unpaired t test in B, D, F. Two-way ANOVA in H (interaction: F=5.257, df=1; M2 layers: F=184.2, df=1; genotype: F=12.19, df=1) with Sidak’s multiple comparisons (WT 1-3 v. zQ175 1-3 p=0.6533, WT 5-6 v. zQ175 5-6 p=0.0022) and Tukey’s multiple comparisons (WT 1-3 v. WT 5-6 p<0.0001, zQ175 1-3 v. zQ175 5-6 p<0.0001)]. *p<0.05, **p<0.01, ****p<0.0001.

**Supplementary Figure 5. Comparison of spatial transcriptomic profiles across striatal regions and Gene Ontology Molecular Function analyses between WT and zQ175 mice. (A, B)** Venn diagrams of DEGs unique to each comparison between regions in WT (A) and (B) zQ175 from 10x Visium transcriptomic analyses. **(C, D)** Gene Ontology molecular function analysis of zQ175 compared to WT in M2 (C) and DMS (D). **(E, G)** Volcano plot of DEGs inzQ175 compared to WT in the DLS (E), CMS (F), and CLS (G). **(H-J)** Gene Ontology molecular function analysis of DEGs from E-F.

**Supplementary Figure 6. Ablation of GFAP+ astrocytes in the DMS of WT mice does not affect white matter fascicles. (A, B)** Immunostaining of GFAP and MBP in coronal (A) and sagittal sections (B) of 18-month-old WT mice injected with GFAP^CRE^ or GFAP^CRE^-DTA. Scale bar: 50 µm. **(C, D)** Quantification of the number of MBP fascicles (C), and the size of the MBP fascicles (E) from images in A-B, (n = 3-4 mice/group). **(E)** Quantifications of whole striatum average count of MBP fascicles in zQ175 mice injected with GFAP^CRE^ or GFAP^CRE^-DTA mice, (n=6-8 mice/group). **(F)** MBP immunostaining of a coronal section of zQ175 mice injected with GFAP^CRE^ and GFAP^CRE^-DTA mice containing DMS, corpus callosum (c.c.) and cortex (Ctx). **(G)** Quantification of c.c. thickness from images in F, (n = 9-11 mice/group). Student’s t-test is applied to C, D, E and G. ns = not significant. Error bars denote mean ± SEM.

**Supplementary Figure 7. Ablation of GFAP+ astrocytes in the DMS does not affect motor, anxiety or spatial memory behaviors. (A, B)** Open Field testing; time spent in the center of the field (A) and total distance traveled (B) in WT and zQ175 injected with GFAP^CRE^ and GFAP^CRE^-DTA. **(C-F)** Light-Dark Box test; (C) Time spent in the dark and light zone, (D) % time spent only in the light zone, (E) number of entries into dark and light zone, and (F) latency to first entry into the dark zone. **(G-L)** Y-Maze spatial recognition; (G) Number of entries into the familiar and novel arm and (H) time spent in each arm Two-way ANOVA. (I) Number of arm entries and (J) and time spent in each arm for zQ175 injected with GFAP^CRE^ mice. (K) Number of arm entries and (L) time spent in each arm of zQ175 injected with GFAP^CRE^-DTA mice. All analyses were conducted in n = 4-6 mice/group. One-way ANOVA in A, B, D, F. Two-way ANOVA with Tukey’s multiple comparisons in C, E, G and J. Unpaired t-test in H-L. Only significant comparisons are shown. *p<0.05, **p<0.01. Error bars denote mean ± SEM.

## Notes

### Competing Interest Statement

The authors have declared no competing interest.

