## Supplementary Figures for "White matter-like astrocytes in the dorsomedial striatum regulate neuropathology and motivated behaviors in a mouse model of Huntington’s disease"

### Slide 1
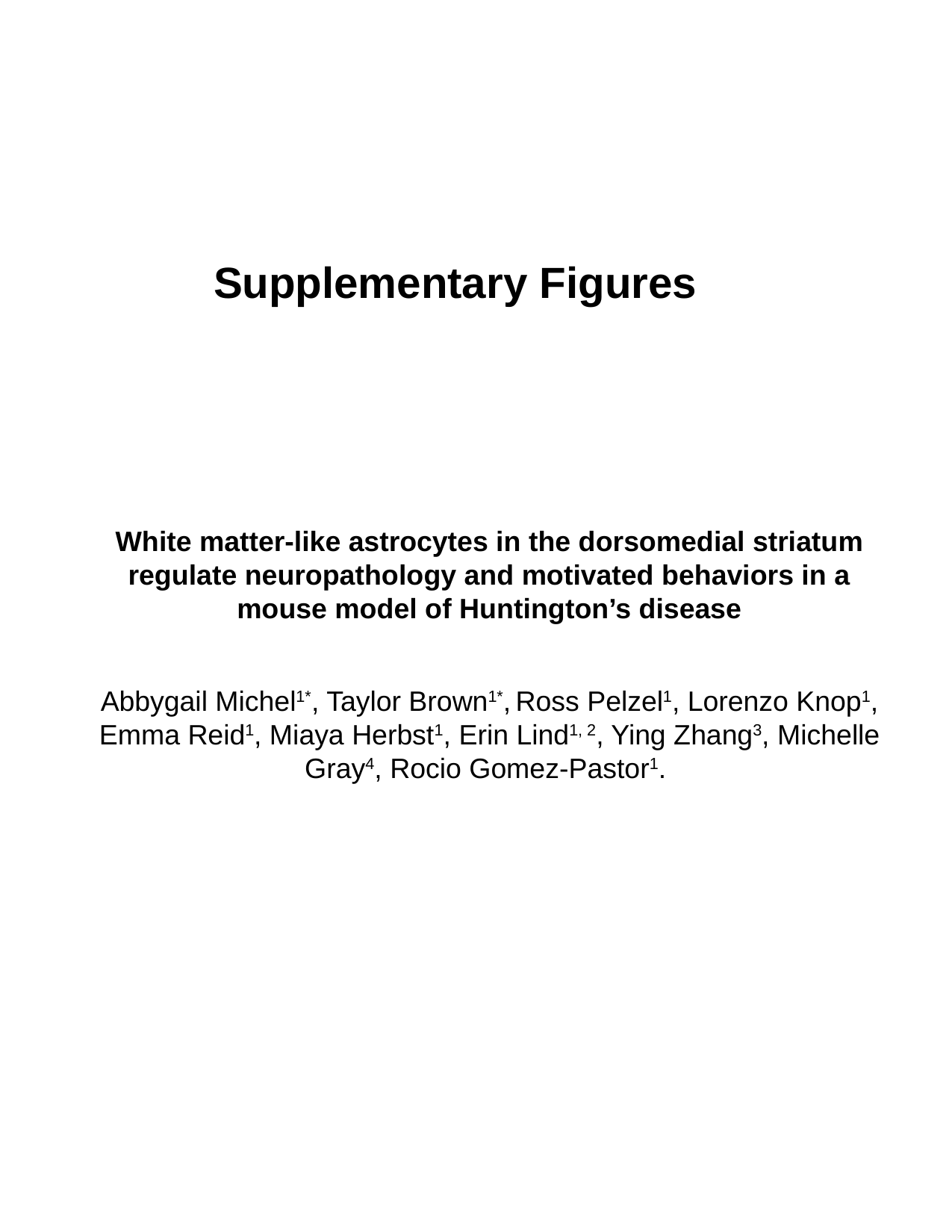

Supplementary Figures
White matter-like astrocytes in the dorsomedial striatum regulate neuropathology and motivated behaviors in a mouse model of Huntington’s disease
Abbygail Michel^1*^, Taylor Brown^1*^, Ross Pelzel^1^, Lorenzo Knop^1^, Emma Reid^1^, Miaya Herbst^1^, Erin Lind^1, 2^, Ying Zhang^3^, Michelle Gray^4^, Rocio Gomez-Pastor^1^.

### Slide 2
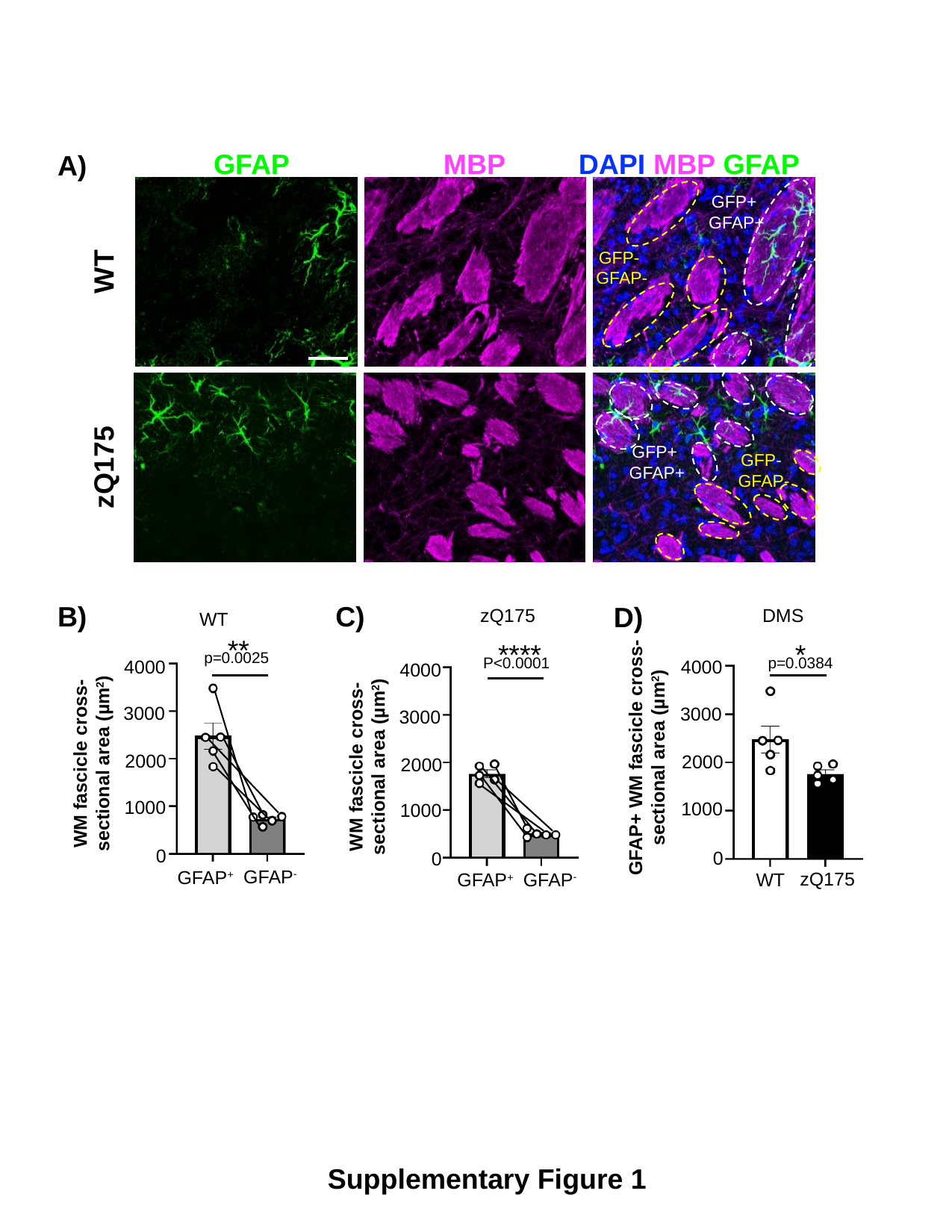

GFAP
MBP
DAPI MBP GFAP
WT
zQ175
A)
GFP+
GFAP+
GFP-
GFAP-
GFP+
GFAP+
GFP-
GFAP-
C)
B)
D)
DMS
*
4000
3000
GFAP+ WM fascicle cross-sectional area (µm^2^)
2000
1000
0
zQ175
WT
zQ175
****
4000
3000
WM fascicle cross-sectional area (µm^2^)
2000
1000
0
GFAP^-^
GFAP^+^
WT
**
4000
3000
WM fascicle cross-sectional area (µm^2^)
2000
1000
0
GFAP^-^
GFAP^+^
p=0.0025
P<0.0001
p=0.0384
Supplementary Figure 1

### Slide 3
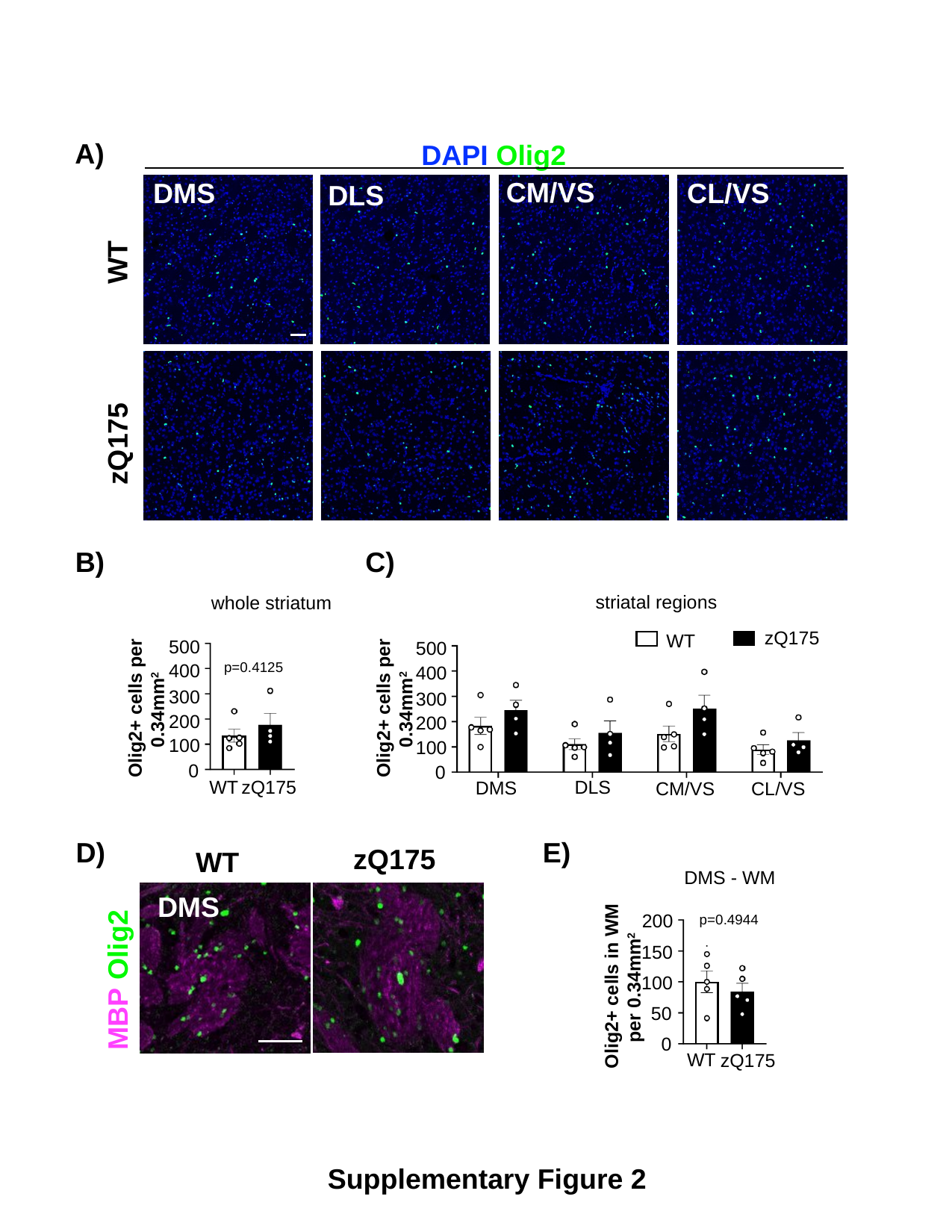

A)
DAPI Olig2
CM/VS
CL/VS
DMS
DLS
WT
zQ175
B)
C)
striatal regions
500
400
300
Olig2+ cells per 0.34mm^2^
200
100
0
DLS
DMS
CL/VS
CM/VS
whole striatum
500
400
300
Olig2+ cells per 0.34mm^2^
200
100
0
WT
zQ175
zQ175
WT
p=0.4125
D)
E)
zQ175
WT
MBP Olig2
DMS
DMS - WM
200
150
Olig2+ cells in WM
per 0.34mm^2^
100
50
0
WT
zQ175
p=0.4944
Supplementary Figure 2

### Slide 4
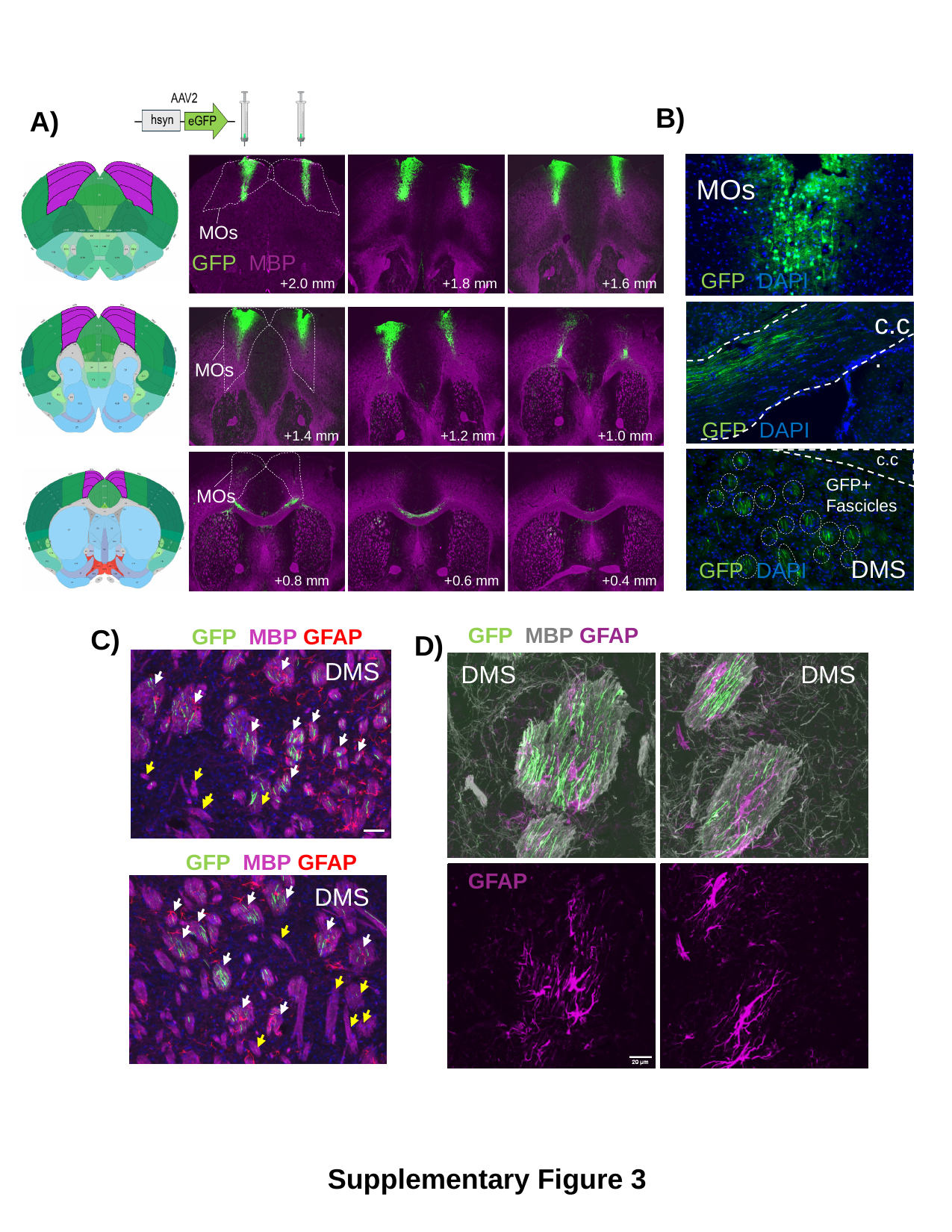

B)
A)
MOs
GFP DAPI
c.c.
GFP DAPI
c.c
GFP+
Fascicles
DMS
GFP DAPI
MOs
GFP MBP
cc
+2.0 mm
+1.8 mm
+1.6 mm
MOs
+1.4 mm
+1.2 mm
+1.0 mm
MOs
+0.8 mm
+0.6 mm
+0.4 mm
GFP MBP GFAP
C)
GFP MBP GFAP
DMS
D)
DMS
DMS
GFP MBP GFAP
DMS
GFAP
Supplementary Figure 3

### Slide 5
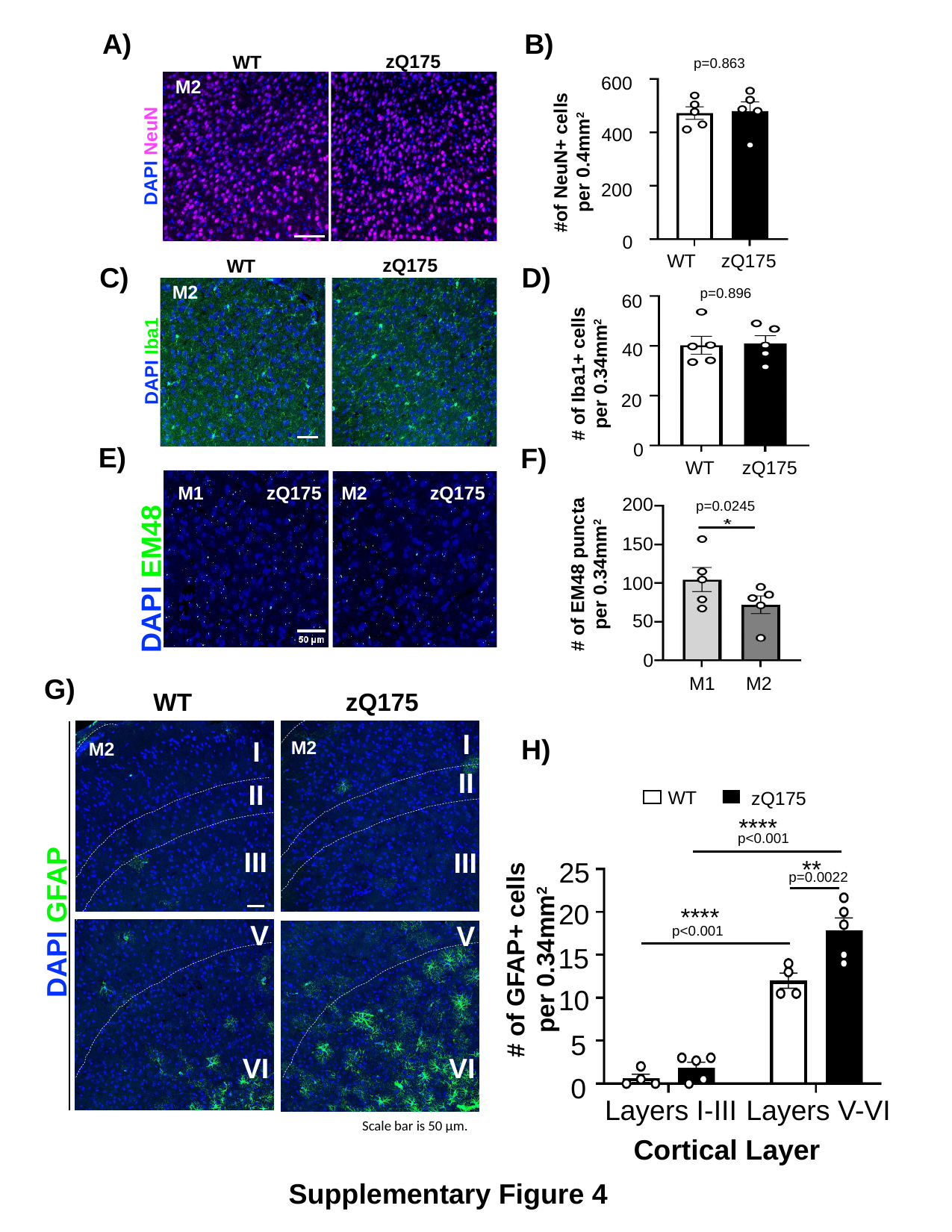

A)
B)
zQ175
WT
DAPI NeuN
p=0.863
600
400
#of NeuN+ cells
per 0.4mm^2^
200
0
zQ175
WT
M2
zQ175
WT
DAPI Iba1
C)
D)
M2
p=0.896
60
40
# of Iba1+ cells
per 0.34mm^2^
20
0
zQ175
WT
E)
F)
M1
zQ175
M2
zQ175
200
p=0.0245
150
# of EM48 puncta
per 0.34mm^2^
100
DAPI EM48
50
0
G)
M1
M2
WT
zQ175
DAPI GFAP
I
I
II
II
III
III
V
V
VI
VI
Scale bar is 50 µm.
H)
M2
M2
WT
zQ175
****
p<0.001
**
25
p=0.0022
20
****
p<0.001
# of GFAP+ cells
per 0.34mm^2^
15
10
5
0
Layers I-III
Layers V-VI
Cortical Layer
Supplementary Figure 4

### Slide 6
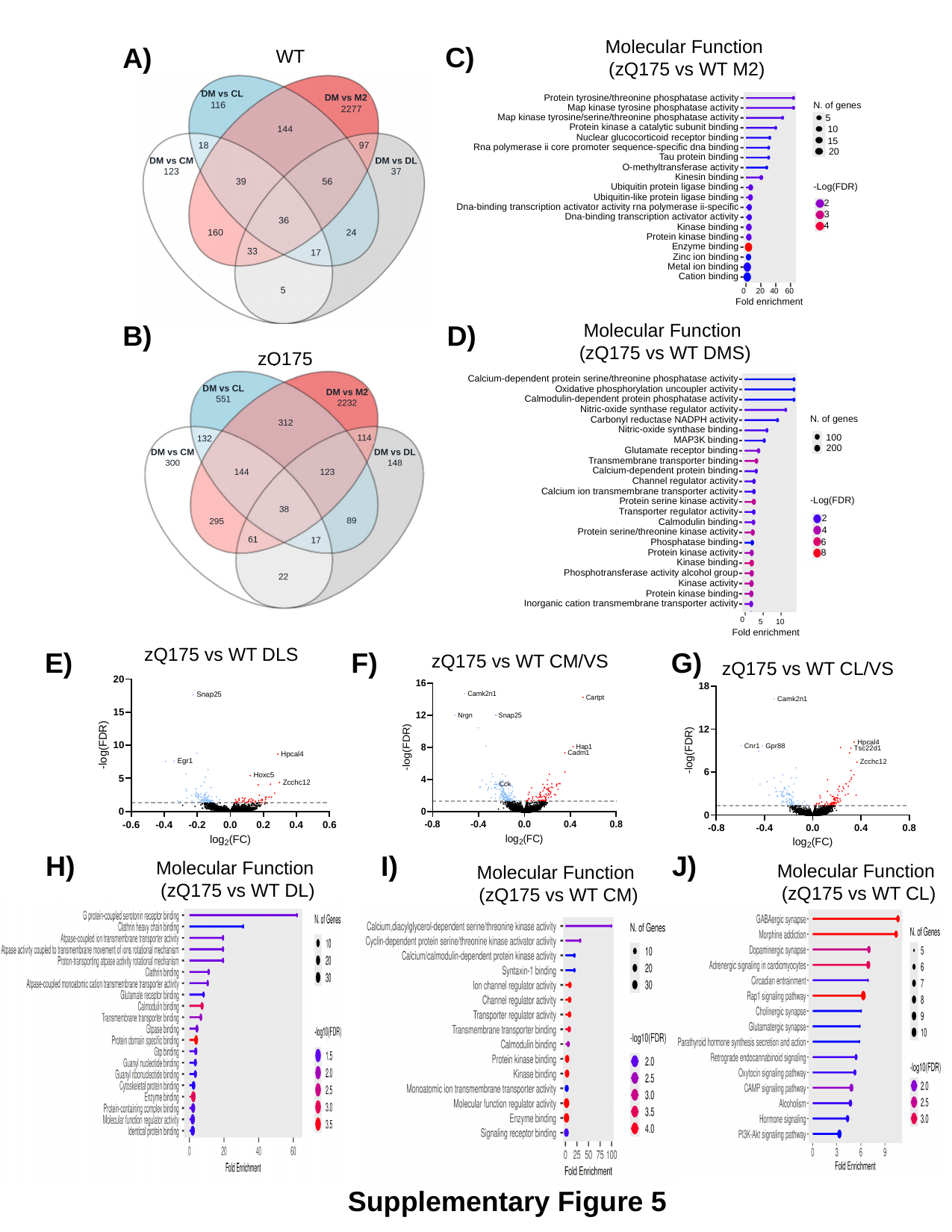

Molecular Function
(zQ175 vs WT M2)
C)
A)
WT
Protein tyrosine/threonine phosphatase activity
N. of genes
Map kinase tyrosine phosphatase activity
Map kinase tyrosine/serine/threonine phosphatase activity
5
Protein kinase a catalytic subunit binding
10
Nuclear glucocorticoid receptor binding
15
Rna polymerase ii core promoter sequence-specific dna binding
20
Tau protein binding
O-methyltransferase activity
Kinesin binding
-Log(FDR)
Ubiquitin protein ligase binding
Ubiquitin-like protein ligase binding
2
Dna-binding transcription activator activity rna polymerase ii-specific
3
Dna-binding transcription activator activity
4
Kinase binding
Protein kinase binding
Enzyme binding
Zinc ion binding
Metal ion binding
Cation binding
0
20
40
60
Fold enrichment
B)
D)
Molecular Function
(zQ175 vs WT DMS)
zQ175
Calcium-dependent protein serine/threonine phosphatase activity
Oxidative phosphorylation uncoupler activity
Calmodulin-dependent protein phosphatase activity
Nitric-oxide synthase regulator activity
N. of genes
Carbonyl reductase NADPH activity
Nitric-oxide synthase binding
100
MAP3K binding
200
Glutamate receptor binding
Transmembrane transporter binding
Calcium-dependent protein binding
Channel regulator activity
Calcium ion transmembrane transporter activity
-Log(FDR)
Protein serine kinase activity
Transporter regulator activity
2
Calmodulin binding
4
Protein serine/threonine kinase activity
Phosphatase binding
6
Protein kinase activity
8
Kinase binding
Phosphotransferase activity alcohol group
Kinase activity
Protein kinase binding
Inorganic cation transmembrane transporter activity
0
5
10
Fold enrichment
zQ175 vs WT DLS
E)
F)
G)
zQ175 vs WT CM/VS
zQ175 vs WT CL/VS
H)
I)
J)
Molecular Function
(zQ175 vs WT DL)
Molecular Function
(zQ175 vs WT CL)
Molecular Function
(zQ175 vs WT CM)
Supplementary Figure 5

### Slide 7
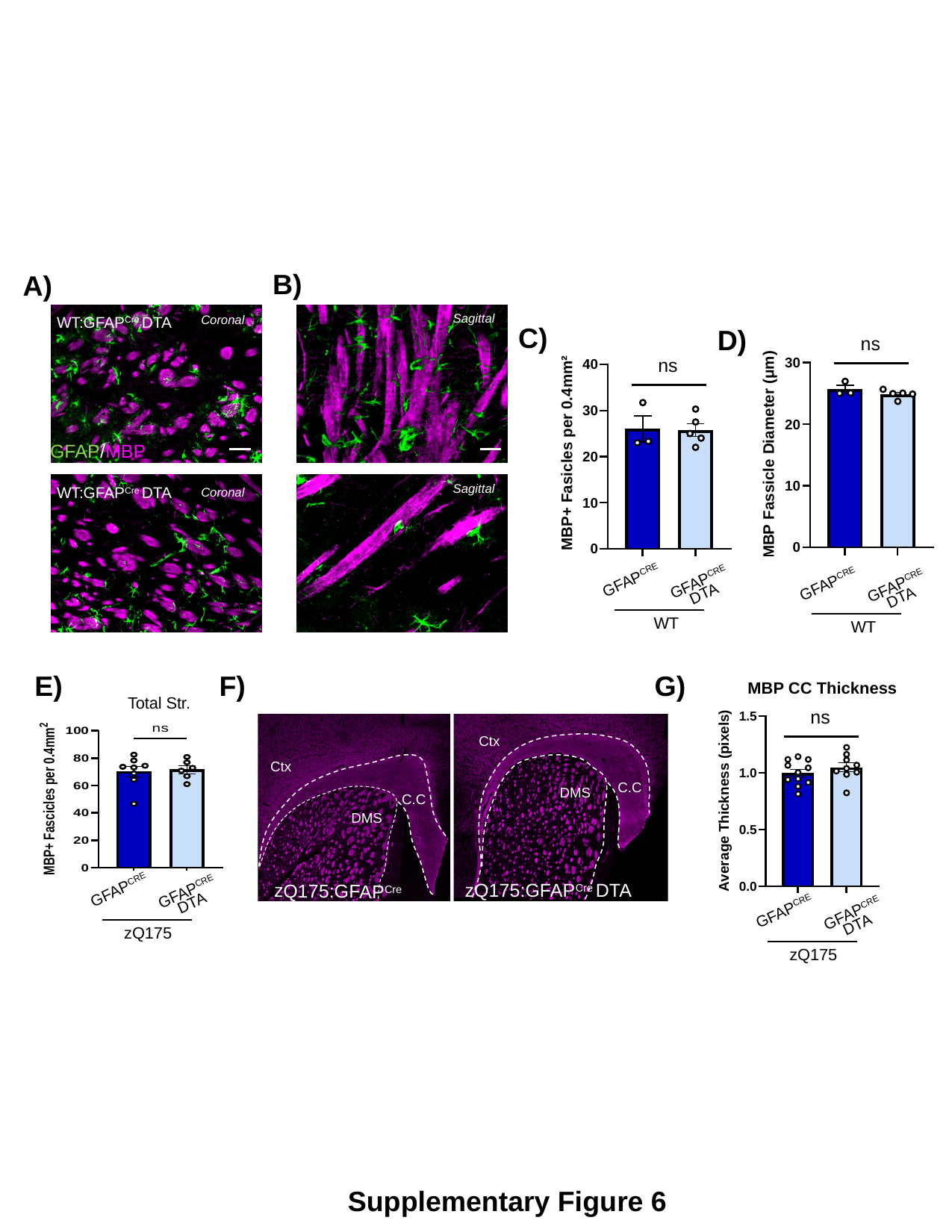

B)
A)
Sagittal
Coronal
WT:GFAP^Cre^ DTA
C)
D)
ns
ns
GFAP/MBP
Sagittal
WT:GFAP^Cre^ DTA
Coronal
GFAP^CRE^
GFAP^CRE^DTA
WT
GFAP^CRE^
GFAP^CRE^DTA
WT
E)
F)
G)
Total Str.
ns
zQ175:GFAP^Cre^ DTA
zQ175:GFAP^Cre^
Ctx
Ctx
C.C
DMS
C.C
DMS
GFAP^CRE^
GFAP^CRE^DTA
zQ175
GFAP^CRE^
GFAP^CRE^DTA
zQ175
Supplementary Figure 6

### Slide 8
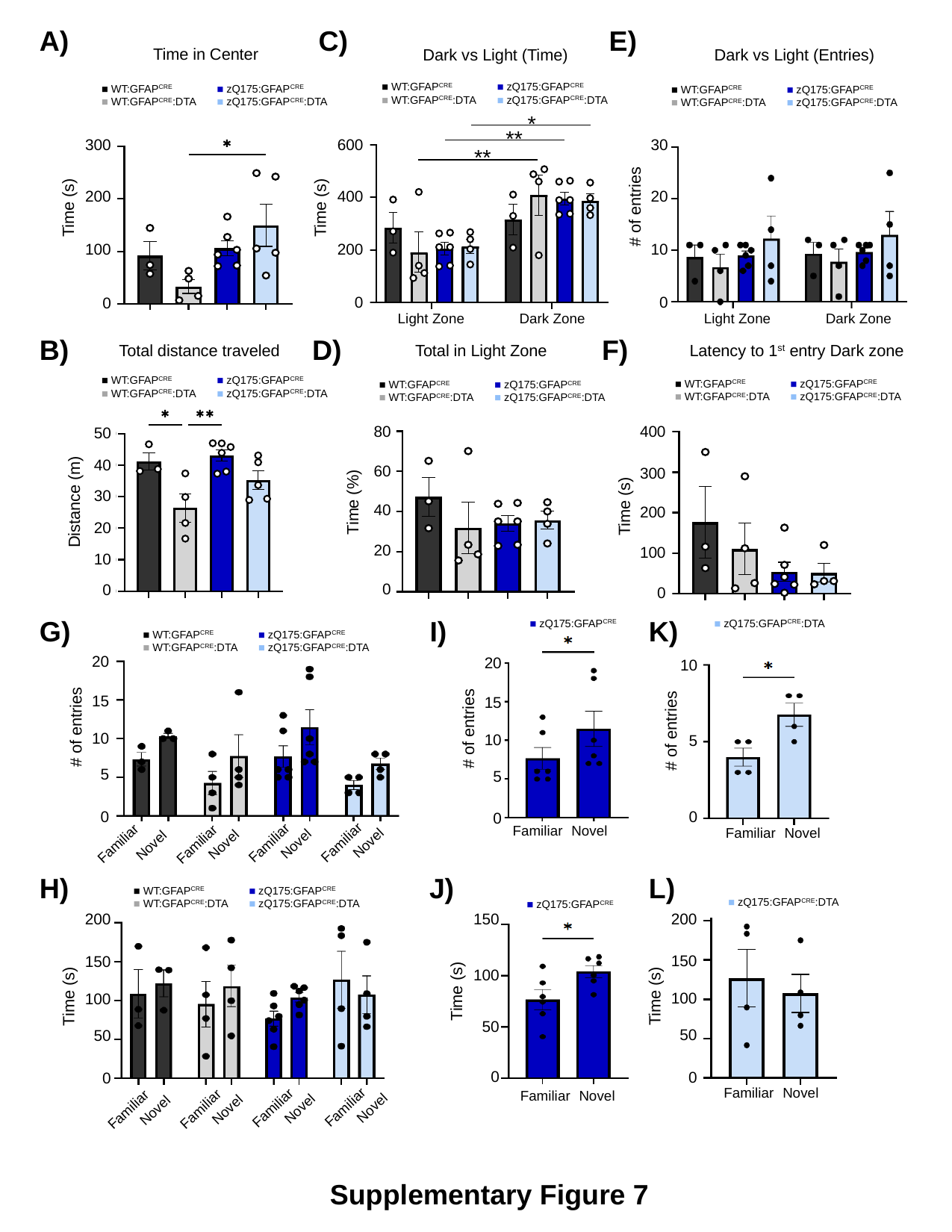

A)
C)
E)
Time in Center
Dark vs Light (Time)
Dark vs Light (Entries)
■ WT:GFAP^CRE^
■ WT:GFAP^CRE^:DTA
■ zQ175:GFAP^CRE^
■ zQ175:GFAP^CRE^:DTA
■ WT:GFAP^CRE^
■ WT:GFAP^CRE^:DTA
■ zQ175:GFAP^CRE^
■ zQ175:GFAP^CRE^:DTA
■ WT:GFAP^CRE^
■ WT:GFAP^CRE^:DTA
■ zQ175:GFAP^CRE^
■ zQ175:GFAP^CRE^:DTA
*
**
600
30
300
**
400
20
200
# of entries
Time (s)
Time (s)
200
10
100
0
0
0
Light Zone
Dark Zone
Light Zone
Dark Zone
B)
D)
F)
Total distance traveled
Total in Light Zone
Latency to 1^st^ entry Dark zone
■ WT:GFAP^CRE^
■ WT:GFAP^CRE^:DTA
■ zQ175:GFAP^CRE^
■ zQ175:GFAP^CRE^:DTA
■ WT:GFAP^CRE^
■ WT:GFAP^CRE^:DTA
■ zQ175:GFAP^CRE^
■ zQ175:GFAP^CRE^:DTA
■ WT:GFAP^CRE^
■ WT:GFAP^CRE^:DTA
■ zQ175:GFAP^CRE^
■ zQ175:GFAP^CRE^:DTA
80
400
50
40
60
300
30
Distance (m)
Time (%)
Time (s)
40
200
20
20
100
10
0
0
0
G)
I)
K)
■ zQ175:GFAP^CRE^
■ zQ175:GFAP^CRE^:DTA
■ WT:GFAP^CRE^
■ WT:GFAP^CRE^:DTA
■ zQ175:GFAP^CRE^
■ zQ175:GFAP^CRE^:DTA
20
20
10
15
15
# of entries
# of entries
# of entries
10
10
5
5
5
0
0
0
Familiar
Novel
Familiar
Novel
Familiar
Familiar
Novel
Familiar
Novel
Familiar
Novel
Novel
H)
J)
L)
■ WT:GFAP^CRE^
■ WT:GFAP^CRE^:DTA
■ zQ175:GFAP^CRE^
■ zQ175:GFAP^CRE^:DTA
■ zQ175:GFAP^CRE^:DTA
■ zQ175:GFAP^CRE^
200
150
200
150
150
100
Time (s)
Time (s)
Time (s)
100
100
50
50
50
0
0
0
Familiar
Novel
Familiar
Novel
Familiar
Familiar
Novel
Novel
Familiar
Familiar
Novel
Novel
Supplementary Figure 7
